# A giant virus from the open sea encodes an extensive metabolic repertoire

**DOI:** 10.64898/2026.12.08.772427

**Authors:** Christopher R. Schvarcz, Petra Byl, Qian Li, Andrian P. Gajigan, Yoshimi M. Rii, Anne-Claire Baudoux, Kelsey A. Allen, Matthew J. Church, Kyle F. Edwards, Grieg F. Steward

## Abstract

Large, DNA-containing viruses in the phylum *Nucleocytoviricota* encode broad suites of proteins involved in cellular metabolism. Here we describe Florenciella sp. virus SA1 (FloV-SA1), a virus isolate that further expands the metabolic repertoire documented in a single virus strain. FloV-SA1, isolated from the central North Pacific Ocean, exhibits a broad host range, infecting multiple orders of mixotrophic unicellular algae in the class Dictyochophyceae. Phylogenetic analysis places FloV-SA1 as only the third cultivated member of the family *Schizomimiviridae* (order *Imitervirales*, phylum *Nucleocytoviricota*). The FloV-SA1 nucleocapsid is approximately 365 nm in diameter with an envelope that extends its profile to over 400 nm. The 1.38 Mbp genome of FloV-SA1 encodes 1,465 predicted genes. The virion size and genome length of FloV-SA1 make it one of the largest known phytoplankton-infecting viruses. FloV-SA1 encodes most of the enzymes in the glycolysis/gluconeogenesis pathways and the tricarboxylic acid (TCA) cycle, and an unprecedented number of enzymes involved in carbohydrate metabolism (n = 42), particularly the synthesis of nucleotide-activated saccharides. It also encodes a near-complete pathway for the synthesis of phosphatidylethanolamine (PE), a major phospholipid in biological membranes. We hypothesize that the PE and nucleotide sugars are used in the formation of the unusual envelope of the FloV-SA1 virion, which may aid in virion uptake, perhaps by mimicking the membranes of the host’s bacterial prey. The many FloV-SA1 genes related to carbon metabolism and biosynthesis may promote a degree of autonomy during viral replication that facilitates the broad host range of this virus.

**Significance:** The genome sequence of FloV-SA1, an algae-infecting giant virus isolated from the North Pacific Ocean, broadens the scope of known viral metabolism and hints at novel mechanisms of viral adaptation. The virus encodes most of the glycolysis, gluconeogenesis, tricarboxylic acid cycle, and phospholipid biosynthesis pathway enzymes and an unprecedented repertoire of carbohydrate metabolism genes, suggesting an unusual degree of metabolic autonomy of the virus during replication. The membrane observed around the virion capsid, together with the presence of numerous lipopolysaccharide synthesis genes in the genome, raises the intriguing possibility that the virus mimics bacterial surface properties, triggering phagotrophy to gain access to the host cells. Testing such hypotheses is greatly facilitated by having a cultivated model system.

## Introduction

The discovery of giant viruses has captured the interest of the scientific community, and research continues to uncover novel examples of their richness in morphologies, metabolic pathways, and infection strategies (1). Although all viruses remain fundamentally distinct from cellular life (replication by assembly, rather than by growth and fission), the discovery of ever larger viruses has made it clear that size is not a suitable criterion for distinguishing viruses and cells. The largest virions are up to 1.5 µm in length (2) and the largest reported viral genome is 2.8 Mb (3), which exceed the cell dimensions and genome sizes of many free-living prokaryotes. The predicted coding potential of larger viral genomes is also vast, and they encode diverse metabolic genes related to those used for common cellular processes such as translation (4), fermentation (5), glycolysis (6), and the TCA cycle (6, 7).

Here we describe a giant virus isolate, Florenciella sp. virus SA1 (FloV-SA1), that further expands the frontier of virus metabolic potential. FloV-SA1 was isolated from the central North Pacific Ocean and infects multiple orders of marine unicellular heterokont algae in the class Dictyochophyceae. These small (3–6 µm) flagellate hosts are phagotrophic mixotrophs (8, 9), meaning they are photosynthetic but also predators. They feed on bacteria, including cyanobacteria in the genus *Prochlorococcus* (9, 10), which are major contributors to open ocean primary productivity (11). FloV-SA1 encodes most of the enzymes in the glycolysis/gluconeogenesis pathways and the TCA cycle, and an unprecedented number of enzymes involved in carbohydrate metabolism, particularly the synthesis of nucleotide-activated saccharides. It also encodes a near-complete pathway for the synthesis of phosphatidylethanolamine (PE), a major phospholipid in biological membranes (12, 13). We hypothesize that the PE and nucleotide sugars are used in the formation of the unusual envelope of the FloV-SA1 virion, which may aid in virion uptake, and which may even mimic the membranes of the host’s natural prey thereby promoting uptake.

## Results

The FloV-SA1 nucleocapsid is up to 365 ± 35 nm in diameter in the longest dimension and has an envelope that extends its diameter past 400 nm (Fig. 1A-C, E-F, H-I). The envelope can be seen on mature FloV-SA1 virions inside infected cells, suggesting it is not acquired by budding from the host cell (Fig. 1C; Supplementary Fig. S1). The nucleocapsid possesses a portal from which a long, tube-like structure (425 ± 60 nm length, 60 ± 10 nm width) is sometimes seen projecting out of and through the envelope, with DNA-like material excreted from it (Fig. 1J-H; Supplementary Fig. S2). We hypothesize this structure is packaged within the virion core (Supplementary Fig. S3) and ejected during infection to deliver the viral genome into the host cell. A cluster of Wiffle ball-like structures associated with a globular body were apparent in a lysate by scanning electron microscopy (Fig. 1G). Based on their size and geometry, these may be intermediate stages of virion assembly with capsid vertices not yet assembled. FloV-SA1 is among the largest viruses reported to infect a marine alga, sharing a similar capsid size to the Prymnesium kappa RF01 virus (PkV-RF01), which has a capsid diameter initially reported to be 310 nm based on thin sections (14) but up to 400 nm by cryo-electron microscopy (15). Structurally the viruses appear to be quite different, with PkV-RF01 having multiple internal membranes, no envelope, and no evidence of an external tail-like projection.

**Fig. 1.**
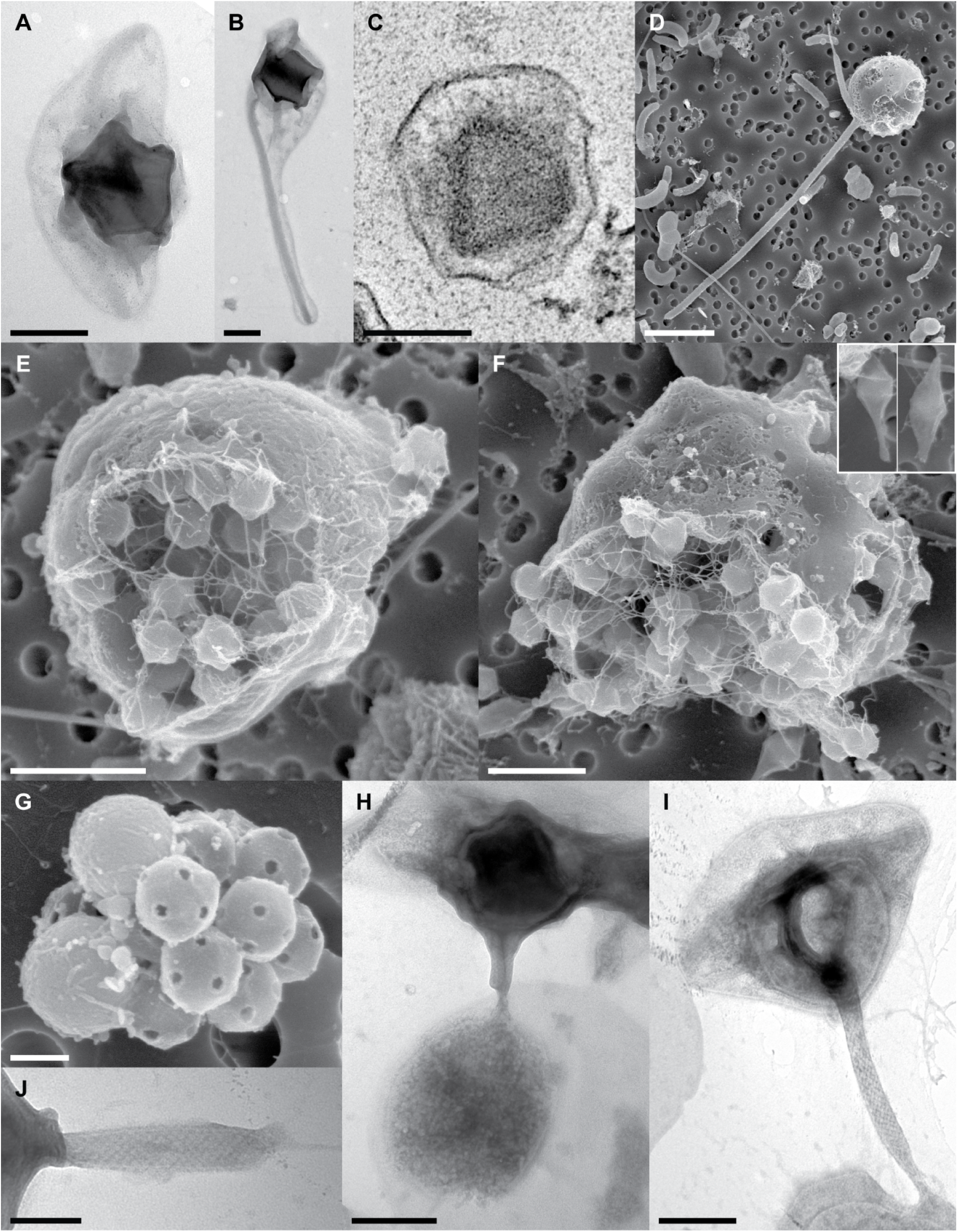
Electron micrographs of FloV-SA1 and its host *Florenciella*. (A, B) Examples of negatively stained FloV-SA1 virions, where the envelope is seen stretched to different sides. (C) Ultrathin section of an enveloped virion within the cytoplasm of an infected cell. (D) A healthy *Florenciella* cell. (E, F) Partially lysed infected *Florenciella* cells with protruding FloV-SA1 viruses. Inset in F shows examples of virions with stretched envelopes observed outside of the cell, on the support filter membrane. (G) Intermediate stage of FloV-SA1 virus assembly, where partially formed virions lacking vertices are observed emitting from unknown spherical bodies. This structure was encountered in the SEM preparation and likely separated from a damaged infected cell. (H–J) Negatively stained FloV-SA1 virions showing a spike tube ejected from the virion’s portal. The pattern on the spike tube resembles a biaxial braid and DNA-like material is often seen excreting from the tube. (A-C), (H–J) are transmission electron micrographs and (D-G) are scanning electron micrographs. Scale bars are 200 nm for (A–C) and (G–I), 2 µm for (D), 1 µm for (E) and (F), and 100 nm for (J).

Both the envelope and tail-like projection on FloV-SA1 expand the overall virion volume, and these additional structures were also observed on another mixotroph-infecting giant virus isolated from the central North Pacific, ChrysoHV (16). Such virion structures may be important traits of viruses infecting phago-mixotrophs because phagocytosis rates increase with particle size (17). The envelope structure flattens into irregular, oblong shapes when viewed by negative-staining TEM or SEM (Fig. 1A-C, F, H-I; Supplementary Fig. S1B-F; Supplementary Fig. S2B-C, E-F; Supplementary Fig. S3B-D, F), and the major axis ranges from 885-1,465 nm. Notably, the other cultivated Imitervirid encased in an envelope structure, the Naiavirus (18), infects a phagotrophic amoeba. Tailed virion structures are rare among cultivated nucleocytoviricots, and the braided protein structure projection on FloV-SA1 (Fig. 1 J-I, Supplementary Fig. S2B-C), represents a unique morphology not observed on other tailed isolates such as Tupanviruses (19), Naiavirus (18), and ChrysoHV (16). Environmental surveys have identified viruses from subtropical (20) and polar (21) sites with similar braided protein tail structures, but these viruses remained uncultivated.

In host range tests, FloV-SA1 infected a broad range of marine dictyochophytes (Supplementary Fig. S4; Supplementary Table S1). The virus was initially isolated on a strain of *Florenciella* (order Florenciellales) and shown to produce ca. 46 ± 8 viruses per infected cell (Supplementary Fig. S5; Supplementary Table S2), but FloV-SA1 also lysed many other strains in this genus (14 of 26 strains tested) and even isolates from other taxonomic orders within the Dictyochophyceae. These included three of four tested strains in the genus *Rhizochromulina* (order Rhizochromulinales) and all four of the tested strains in an order-level clade of marine dictyochophytes without an official taxonomic name, previously referred to as Dictyochophyte clade-X or DictyX (9). All of these latter dictyochophyte strains were isolated from the same location in the North Pacific as the *Florenciella* host on which FloV-SA1 was initially isolated. The type of habitat from which FloV-SA1 was isolated, namely, nutrient-poor open ocean waters with low cell concentrations and high diversity, is expected to provide a strong selection pressure for broader host range (22). A broad host range, in turn, may be facilitated by a large genome size and coding capacity, which presumably allows for greater autonomy from, or more versatile manipulation of, the metabolic machinery of host cells. Entry by phagocytosis is also expected to result in mutually reinforcing selection for larger size and broad host range (22).

Although the host range for FloV-SA1 was broad, the data for the *Florenciella* isolates suggests an influence of habitat on susceptibility to infection. Most of the *Florenciella* strains isolated from seawater in the North Pacific (12 of 16 tested) and both strains from the South Pacific were lysed when challenged with FloV-SA1, but none of the eight *Florenciella* isolates from the North Atlantic (English Channel and North Sea) were lysed. All of the Pacific strains were isolated from areas of the ocean with high light but low nutrients. These conditions favor eukaryotic algae that are phagotrophic mixotrophs, because, like carnivorous plants, they can subsidize their nutrient requirements through predation (23). Indeed, all of the susceptible North Pacific dictyochophyte strains are known phagotrophic mixotrophs (9), and FloV-SA1 likely enters the cell via phagocytosis as observed for other giant viruses (24, 25). The Atlantic strains were from temperate, nutrient-rich waters, which tends to favor strict autotrophs. If the North Atlantic strains are non-phagotrophic, this could render them functionally immune (26), but this remains to be tested.

Phylogenetic analysis based on eight conserved marker genes (27) places FloV-SA1 within the *Schizomimiviridae* (28) family in the *Imiterivirales* order of the phylum *Nucleocytoviricota* (Fig. 2). There are only two other cultivated viruses within this clade, both of which also infect algae: PkV-RF01 (14, 15), the closest virus isolate relative of FloV-SA1, and Aureococcus anophagefferens virus (AaV) (29). Among all reported virus genomes, FloV-SA1 is most closely related to a 972,378 bp environmental giant virus metagenome assembled genome (GVMAG) originating from sediment samples collected in the Black Sea: JGI IMG viral OTU vOTU_00016403, with uncultivated viral genome ID IMGVR_UViG_GVMAG-M-3300009529-9_000001.

**Fig. 2.**
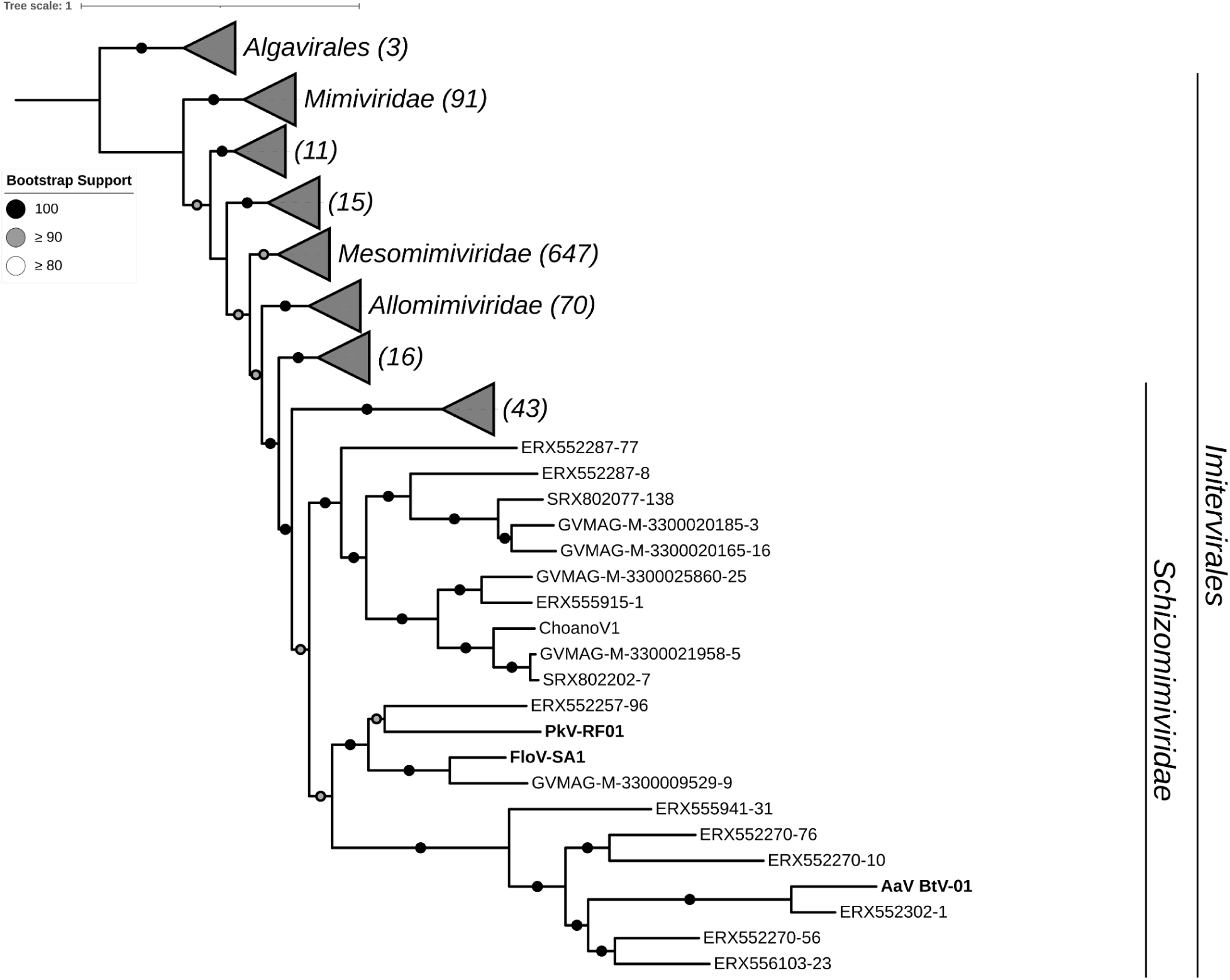
Maximum likelihood (ML) phylogeny of the *Imitervirales* order rooted with an *Algavirales* outgroup, based on an alignment of 4 to 8 concatenated marker genes (RNAPL, RNAPS, PolB, TopoII, SFII, TFIIB, A32, VLTF3). The number of taxa within each collapsed clade is provided in parenthesis. Phylogenetic reconstruction places FloV-SA1 within the *Schizomimiviridae* family. It is one of the 3 cultivated isolates (bold) within this family. Abbreviations: AaV BtV01, *Aureococcus anophagefferens virus Bt-V01*; ChoanoV1, ChoanoVirus1; FloV-SA1 Florenciella sp. virus SA1; PkV-RF01, *Prymnesium kappa virus RF01*. The tree scale indicates amino acid substitutions.

The 1,380,108 bp linear genome of FloV-SA1 has a low GC content of 23.9% and encodes 1,465 predicted genes, including 50 tRNAs, 1,399 coding sequences (CDSs), and 16 putative pseudogenes (Fig. 4, Supplementary Table S3). 124 CDSs and 44 tRNAs are specifically located on large, inverted repeats (65,776 bp long) present at each end of the genome (Fig. 4). While inverted terminal repeats are known features of some viral genomes (30), these are 41,860 bp longer than the next longest reported in Megavirus Baoshan (31). 48 of the tRNAs decode 15 distinct amino acids, the codons for which are enriched in the FloV-SA1 genome (Supplementary Fig. S6), while two of the tRNAs are suppressor tRNAs matching the TAA stop codon, the most frequently used stop codon in the genome (Supplementary Fig. S7). Three of the pseudogenes (FloV-SA1_323, FloV-SA1_455, FloV-SA1_983) are interrupted by TAA stop codons that are presumably resolved by the suppressor tRNA.

The FloV-SA1 genome encodes an extraordinary number of identifiable metabolic genes (n=175), including the highest number of carbohydrate metabolism-related enzymes seen in any virus (n=42; Fig. 3; Supplementary Fig. S8). These enzymes are involved in complete or near-complete enzymatic pathways for inositol metabolism, glycolysis/gluconeogenesis, phosphatidylethanolamine synthesis, and the synthesis of a suite of nucleotide-activated saccharides (Fig. 4, 5). FloV-SA1 also encodes partial pathways for the TCA cycle and the synthesis of glutathione, pyrimidines, and some amino acids (Fig. 5; Supplementary Fig. S9). The completeness of the gene pathways encoded by FloV-SA1 allows for unprecedented insights into the phenome of the virus. For example, a large number of gene pathways appear to be involved in the synthesis of nucleotide-activated saccharides. Inositol metabolism drives the synthesis of pyruvate, which is used to produce sugars through gluconeogenesis. The sugars are then converted to a number of nucleotide-activated saccharides, which are presumably available for incorporation into membrane polysaccharides and glycoconjugates. There are several clues that allow us to deduce the flow of these pathways, including unidirectional enzymes (Fig. 5), and the presence of important regulatory enzymes such as a bifunctional 6-phosphofructo-2-kinase/fructose-2,6-bisphosphate 2 phosphatase (EC: 2.7.1.105/3.1.3.46) that regulates the switch between glycolysis and gluconeogenesis, a fructose 1,6-bisphosphatase (FBP; EC: 3.1.3.11) that controls a rate-limiting step in gluconeogenesis, and a pyruvate dehydrogenase (acetyl-transferring) kinase (EC: 2.7.11.2), which inhibits pyruvate dehydrogenase and prevents pyruvate from moving into the TCA cycle. Interestingly, FBP is interrupted by a TAA stop codon that becomes a read-through stop in the presence of an anti-TAA suppressor tRNA encoded by FloV-SA1. This may allow FloV-SA1 to control the timing of FBP’s translation and the corresponding upregulation of gluconeogenesis. The TAA stop codon is used to terminate 77% of FloV-SA1 CDSs and expression of anti-TAA tRNAs would likely have a dramatic effect on the proteome. FloV-SA1 also encodes 26 glycosyltransferases, some of which may facilitate transfer of the donor nucleotide sugars to their substrates.

**Fig. 3.**
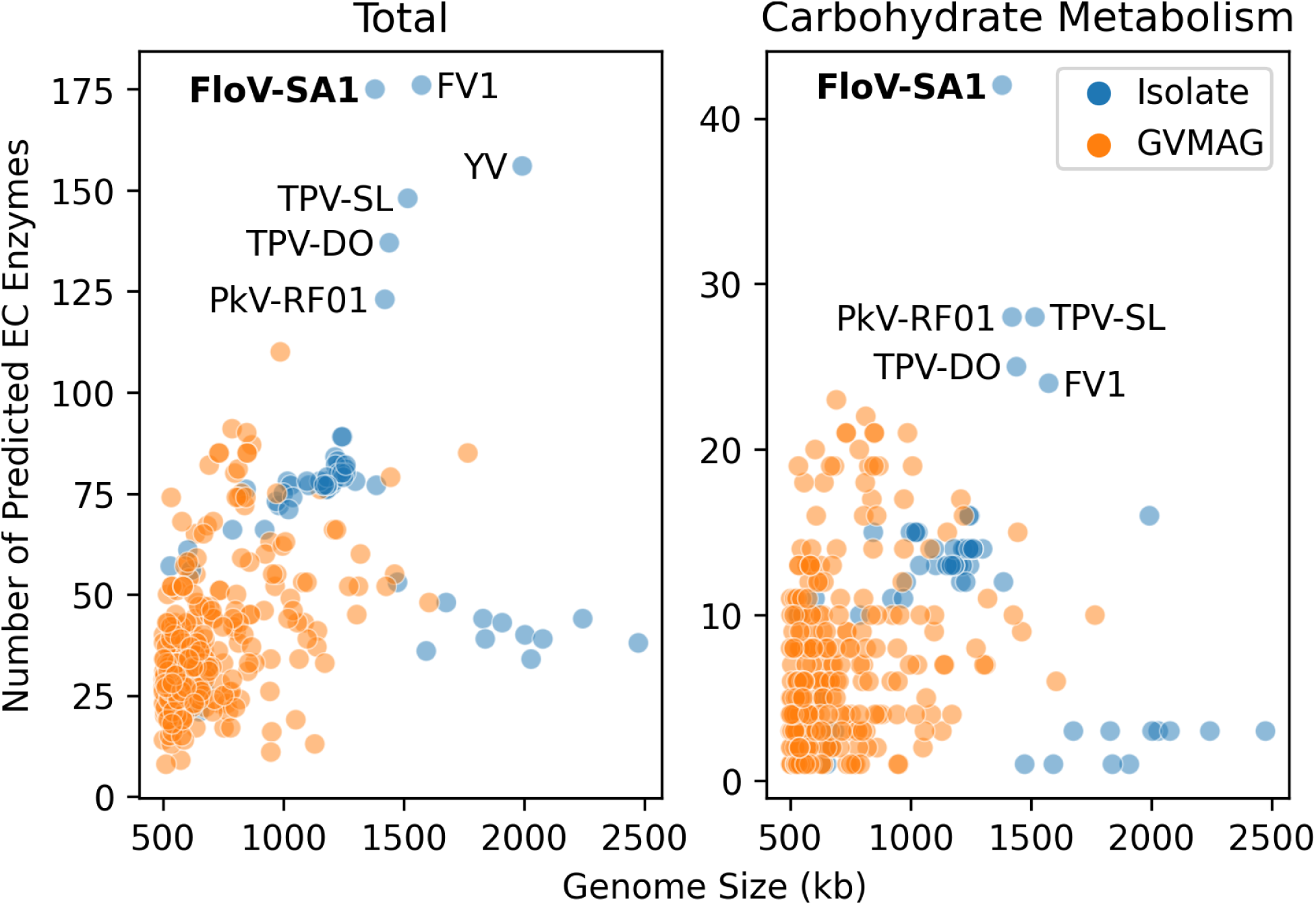
(Left) Total estimated number of unique enzymes (i.e., genes annotated with an Enzyme Commission "EC" number) found in viral genomes > 500 kb. (Right) Number of enzymes with involved in carbohydrate metabolism. Data includes all environmental Giant Virus Metagenome Assembled Genomes (GVMAGs) annotated in the JGI IMG database (orange), as well as all isolate genomes published in the NCBI nucleotide database (blue). Abbreviations are as follows: FloV-SA1, Florenciella sp. virus SA1; FV1, Fadolivirus 1; PkV-RF01, Prymnesium kappa virus RF01; TPV-DO, Tupanvirus deep ocean; TPV-SL, Tupanvirus soda lake; YV, Yasminevirus sp. GU-2018 strain A1.

**Fig. 4.**
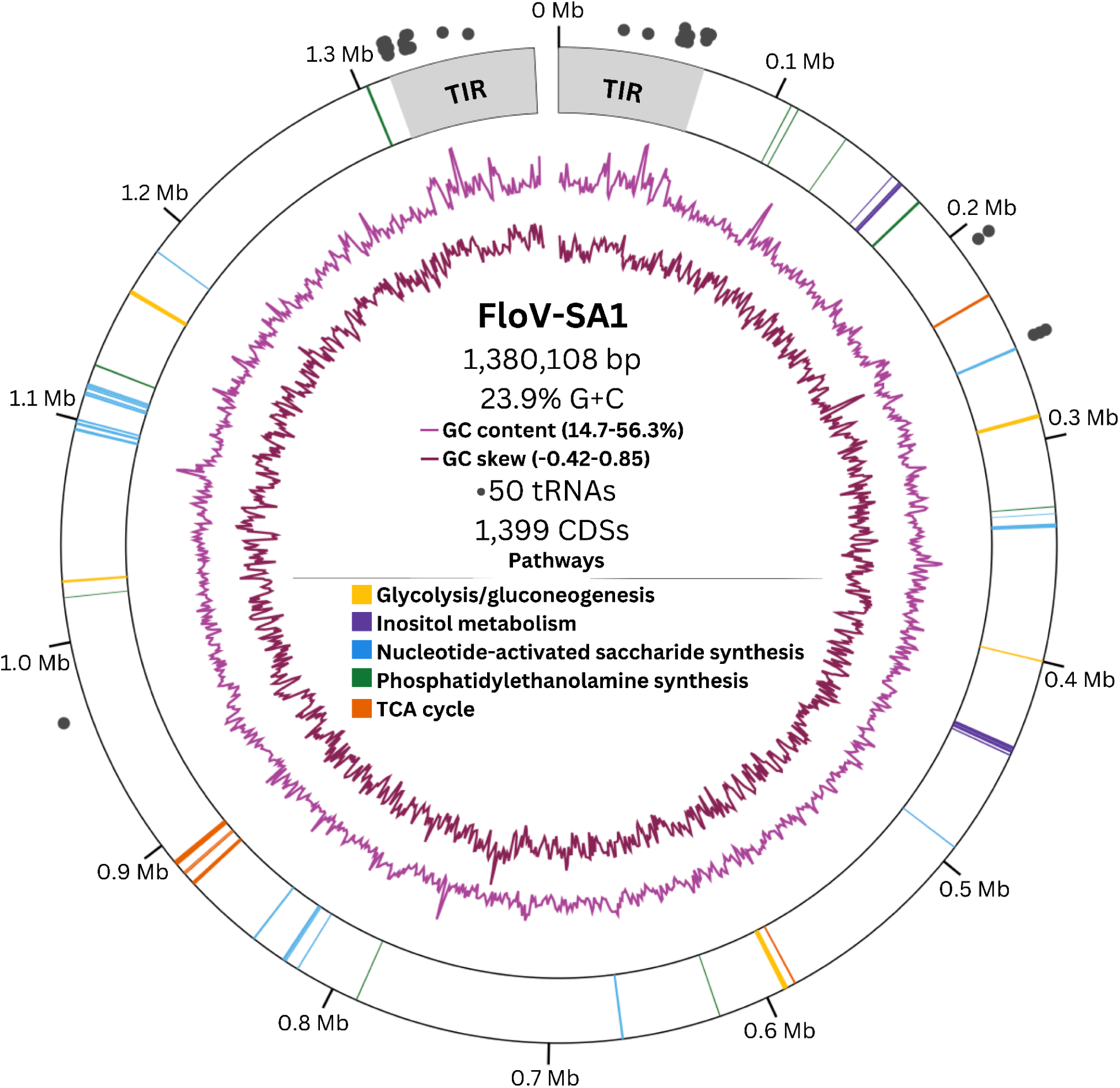
Map of the FloV-SA1 genome highlighting some noteworthy features. The position of tRNA genes are represented by dark gray points just outside the outermost track. The terminal inverted repeats (TIRs; light gray) and different metabolic or biosynthetic pathways such as glycolysis/gluconeogenesis (yellow), inositol metabolism (dark purple), nucleotide-activated saccharide synthesis (blue), phosphatidylethanolamine synthesis (green), and TCA cycle (orange) are shown by colored blocks on the outer track. The innermost tracks denote the GC content (light magenta) and skew (dark magenta) based on a 1,000 bp sliding window.

**Fig. 5.**
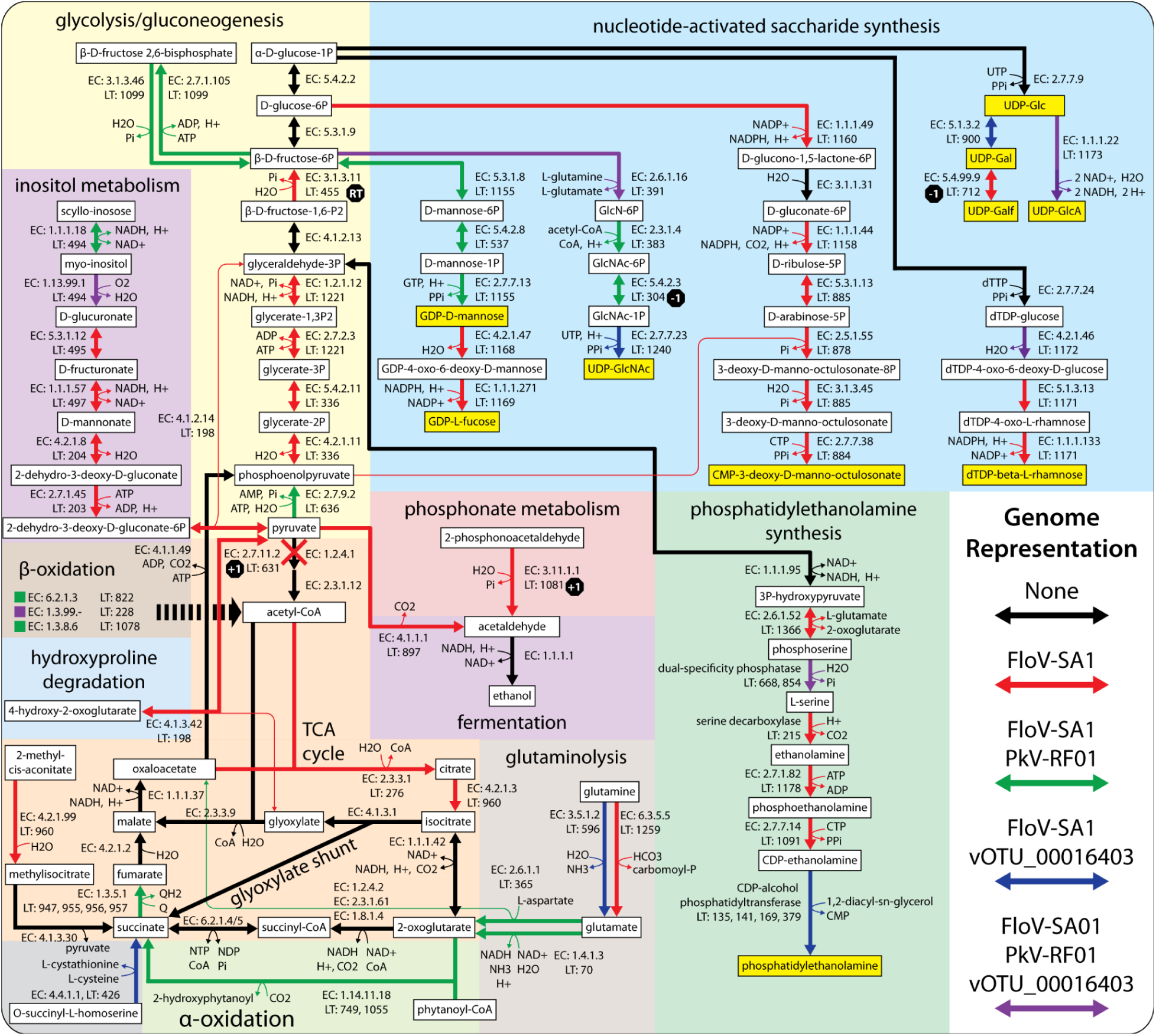
Complete and near-complete metabolic pathways encoded in the FloV-SA1 genome that are related to carbon metabolism and phosphatidylethanolamine synthesis. Arrows represent specific enzymes that catalyze the conversion of various substrates (white and yellow boxes) in the shown pathways. Yellow boxes indicate putative endpoint products that may be used in FloV-SA1 membrane or envelope synthesis. Arrows are colored by the genome(s) in which they are found, among FloV-SA1 and its closest isolate and environmental GVMAG relatives, PkV-RF01 and vOTU_00016403, respectively. Enzymes are labelled with their E.C. number and the FloV-SA1 gene locus tag (LT) number(s), if found. Five of the shown enzymes are pseudogenes in the FloV-SA1 genome and are indicated by the black octagons labelled with the associated frameshift (AA number shift) or “RT” for readthrough, in the case of the EC: 3.1.3.11, which can be resolved by FloV-SA1’s suppressor tRNA.

The extensive repertoire of genes involved in nucleotide, amino acid, and protein synthesis suggest adaptation to increase the autonomy of FloV-SA1 replication. For example, FloV-SA1 encodes multiple genes involved in the biosynthesis of pyrimidines, particularly thymidine, which would support replication of its AT-rich genome (76.1% AT; Supplementary Fig. S9). Furthermore, the most abundant tRNA genes in the genome match the four most abundant amino acids in its predicted proteome (Supplementary Fig. S6), and genes involved in the biosynthesis of two of these amino acids (leucine and isoleucine) are also found in the FloV-SA1 genome (Supplementary Fig. S9).

Despite its large size, the FloV-SA1 genome appears to show very little evidence of lateral gene transfer from its host. Of the 476 FloV-SA1 proteins having BLAST hits in the NCBI RefSeq protein and Marine Microbial Eukaryote Transcriptome Sequence Project (MMETSP; containing 12 dicytochophyte transcriptomes, 4 from *Florenciella* and 1 from *Rhizochromulina*) databases, only 9 proteins had top hits to dictyochophyte proteins (Supplementary Fig. S10; Supplementary Table S4). This contrasts with smaller members of the order *Imitervirales* such as TetV-1, which share considerable protein similarity with that of its host (5). Overall, there were similar numbers of top hits to viruses (n=193) and eukaryotes (n=184), with the highest represented classes being Megaviricetes (n=193) and Dinophyceae (n=51), respectively. Metabolic pathways dominated by eukaryotic top hits included the TCA cycle, inositol metabolism, alpha/beta-oxidation, and glutathione synthesis (Supplementary Table S5). When the search database is expanded to include all non-redundant proteins in NCBI (nr) and virus metagenome-assembled genomes (MAGs) in IMGVR, the highest number of top BLAST hits (n=279) is to its closest phylogenetic relative, vOTU_00016403/GVMAG-M-3300009529-9 (Supplementary Fig. S11). With the expanded database, most of FloV-SA1’s metabolic proteins had top hits to viral MAGs, demonstrating their presence among environmental viruses. However, top hits to these metabolic proteins were spread across multiple viral OTUs (Supplementary Table S5).

A three-way comparison of homologous genes shared between FloV-SA1 and its closest known relatives, PkV-RF01 and vOTU_00016403, reveals that FloV-SA1 shares a greater number of genes with the partial genome of vOTU_00016403 (n=731) than it does with PkV-RF01 (n=651), and all three viruses are predicted to share 455 genes (Supplementary Fig. S12). Despite the higher number of homologs shared with vOTU_00016403, FloV-SA1 shares more of its metabolic gene repertoire with PkV-RF01 (Fig. 5, Supplementary Fig. S9, Supplementary Table S5). Both FloV-SA1 and PkV-RF01 encode all four subunits of the TCA cycle enzyme succinate dehydrogenase (subunits A–D), beta-oxidation enzymes glutaryl-CoA and acyl-CoA dehydrogenase, and glycolysis/gluconeogenesis enzymes phosphoenolpyruvate synthase and 6-phosphofructo-2-kinase/fructose-2,6-bisphosphatase. However, FloV-SA1 encodes many more enzymes involved in glycolysis/gluconeogenesis and the TCA cycle, as well as suites of enzymes involved in inositol metabolism and phosphatidylethanolamine synthesis that are not present in PkV-RF01 (Fig. 5).

## Discussion

Our analysis of FloV-SA1 reveals insights into the metabolic potential of giant viruses and the types of adaptations that may enhance their infectivity. The FloV-SA1 genome is striking for its numerous near-complete metabolic pathways that facilitate gluconeogenesis and nucleotide sugar and phosphatidylethanolamine synthesis, as well its many genes involved in the TCA cycle.

The gene pathways for synthesizing nucleotide sugars and phosphatidylethanolamine are particularly interesting given the role of these compounds in bacterial cell walls. All of the sugars either produced or interconverted by FloV-SA1 genes and pathways (e.g., GDP-D-mannose, GDP-L-fucose, UDP-N-acetylglucosamine, CMP-3-deoxy-D-manno-octulosonate, dTDP-beta-L-rhamnose, UDP-glucose, UDP-galactose, UDP-galactofuranose, and UDP-glucuronic acid) are known components of bacterial cell wall and capsular polysaccharides and glycoconjugates (32, 33). Furthermore, phosphatidylethanolamine (PE) is a dominant membrane lipid in all bacteria, including marine bacteria (12, 13). PE is also commonly found in enveloped viruses (34, 35), where it can aid virus entry into host cells (36). However, the PE found in the envelopes of previously studied viruses is acquired by budding through organellar and cellular membranes and is not synthesized directly by these viruses.

While further work is necessary to understand how the nucleotide sugars and PE are being used in FloV-SA1’s infection cycle, it’s likely they play an important role in the synthesis and function of the virion’s unusual envelope. FloV-SA1 infects a phagotrophic protist, as do all known viruses of comparable size to FloV-SA1 (37), and it’s thought that these viruses enter their hosts through phagocytosis (38). Thus, successful infection of FloV-SA1 may rely on triggering its host’s phagotrophic machinery, which in turn would be aided by the virion’s resemblance to the bacterial prey of dictyochophytes, in terms of both particle size and the composition of its envelope. Validation of this hypothesis will be crucial to understanding the size distribution of viruses in environments where mixo-phagotrophic and phagotrophic protists dominate intermediary food web positions.

## Materials and Methods

### Host and virus isolation

*Florenciella* sp. strain UHM3020 (synonymous with strain AL-45-004C) was isolated from seawater collected from 45 m depth at Station ALOHA (20.75°N, 158°W) on March 2, 2011. A unialgal strain was established by dilution-to-extinction, and cultures were grown in K-Si medium (39) under a 12:12 light:dark cycle with approximately 100 μmol photons m^-2^ s^-1^ using cool white fluorescent bulbs. FloV-SA1 was isolated from the lysate of infected *Florenciella* cells after challenging cells with a sample of concentrated viruses from Station ALOHA. For the virus concentrate, 40 L of seawater was collected from 25 m depth on July 21, 2011 aboard the RV Kilo Moana, during Hawaii Ocean Time-series (HOT) cruise #233. The seawater was filtered through a 0.8 µm pore size Millipore Isopore membrane and concentrated by tangential-flow filtration (TFF) using the Pellicon 2 Mini system (Millipore) with 3 stacked 30 kDa MWCO cassettes. Healthy *Florenciella* culture was inoculated with virus concentrate and monitored for lysis. After continued propagation of the lysate, FloV-SA1 was isolated by multiple rounds of dilution-to-extinction (40), performed in 96-well plates.

### Virus purification

For genome sequencing and electron microscopy of virions, FloV-SA1 was purified by buoyant density gradient ultracentrifugation. 45 L of healthy *Florenciella* culture was inoculated with approximately 1.5% volume FloV-SA1 lysate and incubated until complete culture lysis (9 days). The 45 L lysate was concentrated to 350 mL by tangential flow filtration (TFF) using the same setup described above. To obtain a sufficiently purified virus sample for genome sequencing, the concentrated lysate was separated on multiple, sequential CsCl gradients by ultracentrifugation. Due to difficulties separating FloV-SA1 from co-purifying bacteria, the purification process included treatment of the sample with Triton X-100 detergent to remove some of the bacterial contaminants. See Supplementary Information for a full description of the ultracentrifugation-based purification procedure. CsCl density gradient purification was carried out according to Lawrence and Steward (41), gradients were fractionated using a piston fractionator (Gradient Station, BioComp Instruments, Inc.), and virus-containing fractions were identified by a combination of fluorometric DNA measurements using the Quant-iT dsDNA high sensitivity assay kit (ThermoFisher Scientific), epifluorescence microscopy (42), and electron microscopy using the pseudoreplica method (43). All electron microscopy images were generated using virions purified without the aforementioned Triton X-100 treatment. The buoyant density of FloV-SA1 virions (1.365 g/mL in CsCl) was determined by measuring the density of the peak viral fraction of the final continuous gradient using a positive displacement pipette (41).

### Genome sequencing

FloV-SA1 peak fractions from the final CsCl buoyant density gradient were pooled and exchanged three times with 0.5 mL SM buffer (44) using 100 kDa MWCO ultracentrifugal filters (Millipore Amicon Ultra-0.5). DNA was then extracted using the Masterpure DNA Purification Kit (Epicentre), followed by further column-based purification using the DNeasy Blood & Tissue Kit (Qiagen). DNA sequencing was performed at the Georgia Genomics and Bioinformatics Core using Nextera XT library preparation and sequencing on the Illumina MiSeq platform with 250 bp paired-end reads.

### Genome assembly

The FloV-SA1 genome was assembled using SPAdes v3.6.2 (45). The initial assembly contained three scaffolds of approximate sizes 1.248 Mb, 54 kb, and 11.9 kb. Matching sequences at the ends of the scaffolds allowed them to be connected into a single sequence, where the two smaller scaffolds were joined to form a terminal inverted repeat (TIR) present at each end of the largest scaffold. The scaffolds forming the TIR were sequenced at over twice the coverage of the largest scaffold (1119X and 1122X, compared to 389X), further supporting this arrangement. The hypothesized arrangement of the scaffolds was confirmed using PCR and Sanger sequencing to bridge all gaps. PCR confirmation of the TIRs used a common priming site within the TIR and priming sites specific to each end of the largest scaffold. Additionally, PCR and Sanger sequencing was used to confirm the exact sequence for three regions of short tandem repeats found throughout the genome, which are prone to short-read sequencing assembly errors (Supplementary Methods, and Supplementary Table S6).

### Genome annotation

Gene prediction was performed with Prodigal v2.6.3 using translation table 1 (46). tRNA genes were predicted using tRNAscan-SE v2.0.4 (47). For gene annotation, all predicted protein coding sequences (CDSs) were analyzed by a combination of BLAST (NCBI nr) (48), CD-Search (49), NCBI SPARCLE (50), InterProScan (51), and IMG (52). Annotations were manually assigned after careful review of results from the functional prediction tools. GC content and skew were calculated using a 1,000 bp sliding window using the SeqIO module in Biopython (v1.78) (53). The genome was visualized with the R wrapper package for BioCircos (v0.3.4) (54).

### One-step infection experiment

Six 50-mL *Florenciella* cultures were grown in K medium to their exponential growth phase for the one-step infection experiment. Three cultures were challenged with FloV-SA1 lysate, while the other three cultures served as negative controls. 0.5 mL FloV-SA1 virus lysate was added into the treatment cultures, resulting in an initial viral concentration of ∼2x10^6^ mL^-1^, and 10:1 ratio of virus:host.

Flow cytometry (FCM) samples were collected from both treatment and control cultures every 2-3 hours for a total of 27 hours to track *Florenciella* cell concentrations and, for treatment cultures, virus concentrations. 1-mL FCM samples were fixed with a mixture of glutaraldehyde (0.2% final concentration) and paraformaldehyde (1% final concentration) and incubated for 15 minutes. Pluronic F-68 (Sigma Aldrich) was added to fixed samples (0.01% final concentration) to minimize clumping and cell attachment issues (55). Samples were then flash frozen in liquid nitrogen and stored at -80 °C.

For FCM analysis, samples were thawed at room temperature and stained with 1X SYBR Green I nucleic acid stain (Invitrogen, Waltham, MA USA). Samples from treatment cultures were heated at 80 °C for 10 min in a water bath to enhance staining of FloV-SA1 (56). Concentrations of *Florenciella* and FloV-SA1 were measured on the Attune NxT Flow Cytometer (Thermo Fisher Scientific) and distinguished using green fluorescence, red autofluorescence (*Florenciella)*, and side scatter. For all treatment samples, a 10X dilution (in particle-free seawater) was carried out to maintain a suitable event rate on the flow cytometry (<200-800 events per second). All population gating and data analysis was performed with the Attune Cytometric Software.

FloV-SA1’s burst size was estimated from treatment cultures, where the change in viruses and cells was determined from the end of the latent period to the last time point, and the burst size was calculated as the increase in virions divided by the number of cells lost over this period. An average burst size was calculated from multiple such experiments.

### Host range analysis

The host range of FloV-SA1 was investigated using in-house Dictyochophyceae strains from the culture collection at the University of Hawaiʻi Mānoa (UHM; Honolulu, HI; USA) (n = 24) and *Florenciella* strains from the Roscoff Culture Collection (RCC) at Station Biologique de Roscoff (Roscoff, France) (n = 9; Supplementary Table S1). UHM and RCC strains were challenged by inoculating liquid cultures (1-10 mL) grown in K seawater medium (39) or K medium minus nitrogen sources amended with *Prochlorococcus* prey bacteria (9) with raw FloV-SA1 lysate (1 to 11% final volume). Host mortality was monitored over a 15-22 day incubation period via light microscopy or chlorophyll fluorescence (Perkin Elmer 2030 Multilabel Reader, VICTOR X3, Tecan Spark). Incubation conditions were maintained at 18–24 °C, 100 μmol photons m^-2^ s^-1^, and 12:12 light cycle. All infectivity experiments included negative controls (uninoculated cultures, 1-4 replicates), positive controls (inoculations of known FloV-SA1 host *Florenciella* sp. UHM3020, 2–4 replicates), and 2–4 replicates of the infection challenge. Host mortality results were reproduced two to three times with select UHM strains (*Florenciella* sp. UHM3011, *Florenciella* sp. UHM3020, *Florenciella* sp. UHM3029, DictyX. UHM3054).

### Electron microscopy

Negative staining of virions was performed using either the direct application or the pseudoreplica method (43). Samples were prepared using unfixed raw lysate or CsCl gradient-purified viruses, where the CsCl was removed using 3 exchanges of SM buffer (44) or MSM buffer (41) with a centrifugal ultrafilter (30 kDa or 100 kDa NMWL; Millipore Amicon Ultra-0.5). Virion size measurements were made using ImageJ from Fiji (v2.16.0/1.54p) (57).

For preparing thin sections of infected *Florenciella* cells, ten 27-mL *Florenciella* cultures were inoculated with 3 mL FloV-SA1 lysate and incubated for 48 h 50 m until fixation. For thin sections of healthy *Florenciella*, 45 mL of healthy, uninoculated control culture was also fixed at this time. All cultures were fixed on ice with a ⅙ volume addition of primary fixative (final concentrations: 2% EM-grade paraformaldehyde, 0.1 M sodium cacodylate pH 8, 5 mM calcium chloride, 0.0357 M sucrose) and stored at 4 °C. Due to difficulties pelleting infected *Florenciella* cells, fixed cells were concentrated by centrifugation (3,000 RPM at 4 °C for 15 min) onto a cushion of 66.7% Optiprep in autoclaved filtered seawater and careful aspiration of the dense cell layer from the top of the cushion. For each healthy and infected cell sample, multiple centrifuge tubes were used to process the entire volume, and the cell layers were pooled and concentrated additional times until producing a highly concentrated sample of cells. The final cell concentrate was incubated at 37 °C for 3-5 min, then mixed 1:1 with 4% molten low-melt agarose at 37 °C in a microcentrifuge tube and placed on ice. Using a razor, the solidified agarose was cut into 1 mm cubes and stored in a secondary fixative solution (2.5% EM-grade glutaraldehyde, 0.1 M sodium cacodylate pH 7.2, 5 mM calcium chloride, 0.25 M sucrose) for 2 h, then buffer exchanged twice with cacodylate buffer (CB; 0.1 M sodium cacodylate pH 7.2, 5 mM calcium chloride, 0.25 M Sucrose) for 10 minutes each, and stored overnight in CB. Cubes were post-fixed in 1% osmium tetroxide in CB for 1 h, then dehydrated in a graded ethanol series (30, 50, 70, 85, 95, and 100%) followed by a wash in 100% propylene oxide. Dehydrated cubes were embedded in resin by washing overnight in 1:1 propylene oxide:resin (LX-112), followed by three exchanges in 100% resin for 2–4 h each, and baking samples at 60 °C for 2–3 days. Resin-embedded cubes were thinly sectioned using a diamond knife on a Reichert Ultracut E ultramicrotome and deposited onto 200M copper grids. Grids were stained with 5% uranyl acetate and 0.3% lead citrate and examined with a Hitachi HT7700 electron microscope at the Biological Electron Microscope Facility, located at the University of Hawaiʻi at Mānoa.

Scanning electron microscopy samples were prepared by inoculating 20 mL *Florenciella* culture with 2 mL FloV-SA1 lysate. At 48 h post-inoculation, 15 mL infected culture and 15 mL healthy control culture were fixed by mixing 1:1 with primary fixative (4% glutaraldehyde, 0.2 M sodium cacodylate pH 7.2, 0.35 M sucrose), incubated on ice for 2h, and stored at 4 °C. Fixed cells were gently filtered onto a 13 mm, 0.2-µm pore size polycarbonate filter membrane (Millipore Isopore) in a Swinnex filter holder (Millipore), where they remained for all further processing before critical point drying. Membranes were washed with 0.1 M sodium cacodylate buffer (pH 7.4, 0.35 M sucrose) for 1 h and postfixed for 1 h with 1% osmium tetroxide in 0.1 M sodium cacodylate buffer. The filter was then dehydrated using a graded ethanol series (30, 50, 70, 85, 95, and 100%), followed by 100% propylene oxide. Membranes were then critical point dried in liquid CO_2_ in a Tousimis Samdri-795 critical point dryer. Dried membranes were mounted onto aluminum stubs using double-sided carbon tape, sputter coated with gold-palladium, and imaged on a Hitachi S-4800-I field emission scanning electron microscope.

### Giant virus enzyme comparison

The total count and functional repertoire of enzymes encoded by known giant viruses with genomes >500 kb were compared using EC number annotations (Supplementary Table S7). The comparison included environmental metagenome assembled giant viruses (GVMAGs) from the Joint Genome Institute (JGI) Integrated Microbial Genomes/Virus (IMG/VR) v3 database (58) and virus records from the NCBI nucleotide (nt) database (March 31, 2021) (59). EC numbers for IMG/VR GVMAGs were retrieved from enzyme identifications in their associated Gene records. EC numbers for NCBI records were acquired using the KEGG Automatic Annotation Server (60), and FloV-SA1 EC numbers were acquired using BLAST-KOALA (61). For functional comparisons, EC numbers were matched with all pathways in which they are found, using the KEGG database (March 31, 2021).

### Proteome BLAST analysis

Proteins encoded by the FloV-SA1 genome (including pseudogenes) were searched against known sequences in two ways: (1) blastp against a database including the National Center for Biotechnology Information’s (NCBI) RefSeq proteins (December 26, 2024) (62) and proteins from the Marine Microbial Transcriptome Sequencing Project (MMETSP) (63) and (2) blastp against a database including proteins from the NCBI non-redundant protein (nr) database (August 13, 2024) (59), MMETSP, and the Joint Genome Institute’s (JGI) IMG/VR v4.1 database (64). The first method reveals similarity to proteins found in well-characterized and cultivated taxa, while the second method provides an overview of similarity to most known and reported sequences, including environmental sequences and metagenome-assembled virus genomes.

### Homologous gene analysis with closely related viruses

Putative homologous genes between FloV-SA1 and its closest relatives, PkV-RF01 and vOTU_00016403 (GVMAG-M-3300009529-9), were identified with GET_HOMOLOGUES (65) using the orthoMCL algorithm (66) and presented as a Venn diagram (Supplementary Fig. S12; Supplementary Table S8). For genes of particular interest, such as those encoding the metabolic enzymes presented in Fig. 5 and Supplementary Fig. S9, putative homologs from PkV-RF01 and vOTU_00016403 were inspected individually to ensure an accurate accounting. The presence of PkV-RF01 and vOTU_00016403 homologs for these genes is indicated in Fig. 5, Supplementary Fig. S9, and Supplementary Table S5).

### Phylogenetic analysis

A phylogenetic analysis of FloV-SA1 was performed using the concatenated alignments of eight core proteins (RNAPL, RNAPS, PolB, TopoII, SFII, TFIIB, A32, VLTF3) found to reproduce phylogenetic relationships within the *Nucleocytoviricota* phylum (27). Other sequences belonging to the order *Imitervirales* included in the analysis were retrieved from the giant virus metagenome assembled genomes (GVMAGs, v1) JGI IMG database (67) for metagenome-resolved genomes and the NCBI GenBank database for giant virus isolates. Three *Algavirales* representatives from the NCBI GenBank database served as an outgroup. For inclusion in the analysis, a genome had to meet three criteria: 1) it had to contain four out of the eight core proteins as determined by an hmmsearch (HMMER v3.3.2) (68) with an E-value cut-off of 1 x 10^-10^ per marker gene, 2) the genome could contain no more than 10 copies of any one core protein, and 3) the genome could have no more than four core proteins with multiple copies per genome. This reduced the number of genomes in the analysis from 942 to 927. Amino acid sequences were aligned with MAFFT (v7.310, default settings) (69), and the alignments were trimmed with trimAl (v1.4.1, -gt 0.1) (70) if an alignment site contained more than 10% gaps. The final alignments were concatenated with a python script (https://github.com/NeLLi-team/nsgtree/blob/main/workflow/scripts/concat.py). The workflow for genome quality filtering, protein sequence alignment, trimming, and concatenation were completed with New Simple Genome Tree (nsgtree, v0.43) from the New Lineages of Life group at JGI. The maximum likelihood tree was built with IQ-TREE (v2.2.6) (71) using the LG+F+I+G4 model, and support for the tree was estimated with an approximate likelihood ratio (-alrt 1000) and ultrafast bootstrapping (-bb 1000) each with 1000 replicates. The tree was annotated with iTOL (v6.9.1) (23).

The phylogenetic analysis of susceptible and resistant hosts was based on 43 partial 18S rRNA sequences (position 611-1272 bp) manually curated from the NCBI nt database (September 7, 2024). The sequences were aligned with MAFFT (v7.520, L-INS-i) (69) and then trimmed with trimAl (v1.4.rev15, -gt 0.1) (70) to remove alignment sites with greater than 10% gaps. Evolutionary relationships were inferred with an IQ-TREE (v2.2.6) (71) maximum likelihood model (GTR+I+R) with 1000 approximate likelihood ratio and ultrafast bootstrapping replicates (-alrt 1000 -bb 1000).

## Data availability

The FloV-SA1 genome has been deposited in GenBank with accession number PV424484. Additional information can be found in the Supplementary Information and FigShare (to be published upon acceptance).

## Acknowledgements

This work was supported by National Science Foundation awards OCE 15-59356, OCE 21-29697, and OIA 17-36030 to G.F.S. and K.F.E. and by NSF award EF 04-24599. We thank Tina M. Weatherby and Marilyn F. Dunlap at the University of Hawaiʻi at Mānoa Biological Electron Microscopy Facility for their assistance with scanning electron microscopy and Sam Wilson and the Hawaii Ocean Time-series program for their assistance with sample collection at Station ALOHA (NSF OCE 17-56517).

## Author contributions

C.R.S., G.F.S., K.F.E., P.B., Q.L., K.B., and A.-C.B. contributed to experimental design. Y.M.R isolated the *Florenciella* host. C.R.S. isolated FloV-SA1 and conducted electron microscopy, genomic DNA preparation, genome annotation, comparative genomics, and metabolic gene investigations. P.B. performed host and virus phylogenetic analyses. Q.L. completed genome gap closing and, with G.F.S. and A.P.G., the one-step infection experiment. A.-C.B. conducted host-range experiments using algal strains from the RCC collection, and K.M., P.B., and C.R.S. conducted host-range experiments with the UHM collection. All authors contributed to the interpretation of results. C.R.S, P.B., K.F.E., and G.F.S. wrote the manuscript with input from all authors.

## Supplementary Information

### Purification of FloV-SA1 by CsCl buoyant density gradient ultracentrifugation

A total of seven sequential rounds of CsCl gradient-based purification were used to purify FloV-SA1 for genome sequencing. First, the TFF-concentrated lysate was layered onto CsCl cushions in multiple SW28 rotor tubes (7 mL 1.6 g/mL CsCl in SM buffer, followed by 2 mL 1.1 g/mL CsCl in SM buffer, followed by lysate) and ultracentrifuged for 25,000 RPM for 45 min at 4 °C in a Beckman Coulter Optima XPN80 ultracentrifuge. The cushion gradients were fractionated with the Gradient Station (BioComp Instruments, Inc.) and stored at 4 °C. Fractions containing virus-like particles were identified by epifluorescence microscopy (Suttle and Fuhrman, 2010), pooled, adjusted to 1.3 g/mL with CsCl in SM buffer, layered onto 2 mL 1.6 g/mL CsCl in SM buffer in SW28 rotor tubes, and ultracentrifuged at 25,000 RPM for 91.75 hours at 4 °C. These continuous density gradients were fractionated and screened by epifluorescence microscopy and electron microscopy using the pseudoreplica technique (Doane, 1987). To separate FloV-SA1 virions from co-purifying bacteria, the following additional purification steps were performed. Virus-containing fractions were pooled, adjusted to 1.45 g/mL with CsCl, layered onto a preformed 37-mL linear gradient of CsCl in SM buffer (1.255–1.455 g/mL) in SW28 rotor tubes, and ultracentrifuged at 15,000 RPM for 22.5 h. Fractions enriched with viruses were identified by electron microscopy, pooled, and treated with 1% Triton-X-100 in the presence of protease inhibitors. The sample was then ultracentrifuged onto a CsCl cushion, followed by fractionation and ultracentrifugation onto a continuous gradient. Virus-containing fractions from this gradient were treated with DNase, and purified on two additional continuous CsCl gradients.

### FloV-SA1 genome gap closing and tandem repeat resolution

PCR and Sanger sequencing was used to confirm the connection and orientation of the initial assembled contigs, as well as to confirm the exact sequence for three regions of short tandem repeats found throughout the genome. A complete list of primers and annealing temperatures is provided in Supplementary Table S6. PCR was performed using the Roche Expand High Fidelity PCR System (cat. # 04738268001) according to the manufacturer’s protocol. PCR reactions were purified using the DNA Clean & Concentrator-25 Kit (Zymo Research; cat. # D4033) and sequenced by Sanger methodology at GENEWIZ (South Plainfield, NJ, USA).

---

**Supplementary Fig. S1.**
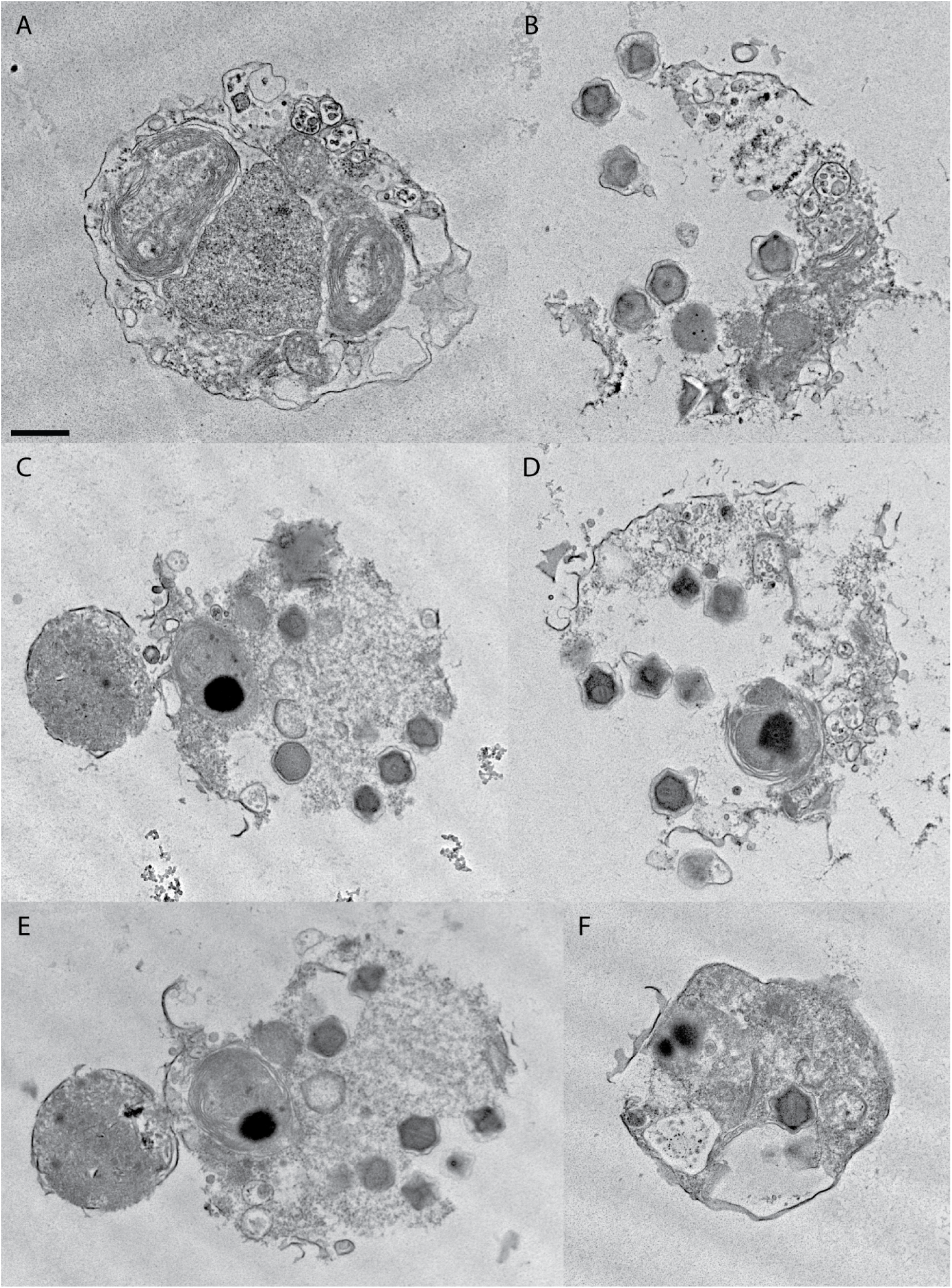
(A) Ultrathin section of a healthy *Florenciella* cell. (B–F) Ultrathin sections of *Florenciella* cells infected with FloV-SA1. Most infected cells are only partially intact, likely due to the fragility of the *Florenciella* cells and their breakage during fixation and sample preparation. In all cases, enveloped virions can be seen within the cytoplasm, indicating that the envelope is not obtained by budding from the cell wall. Scale bar in A equals 500 nm and applies to all images.

**Supplementary Fig. S2.**
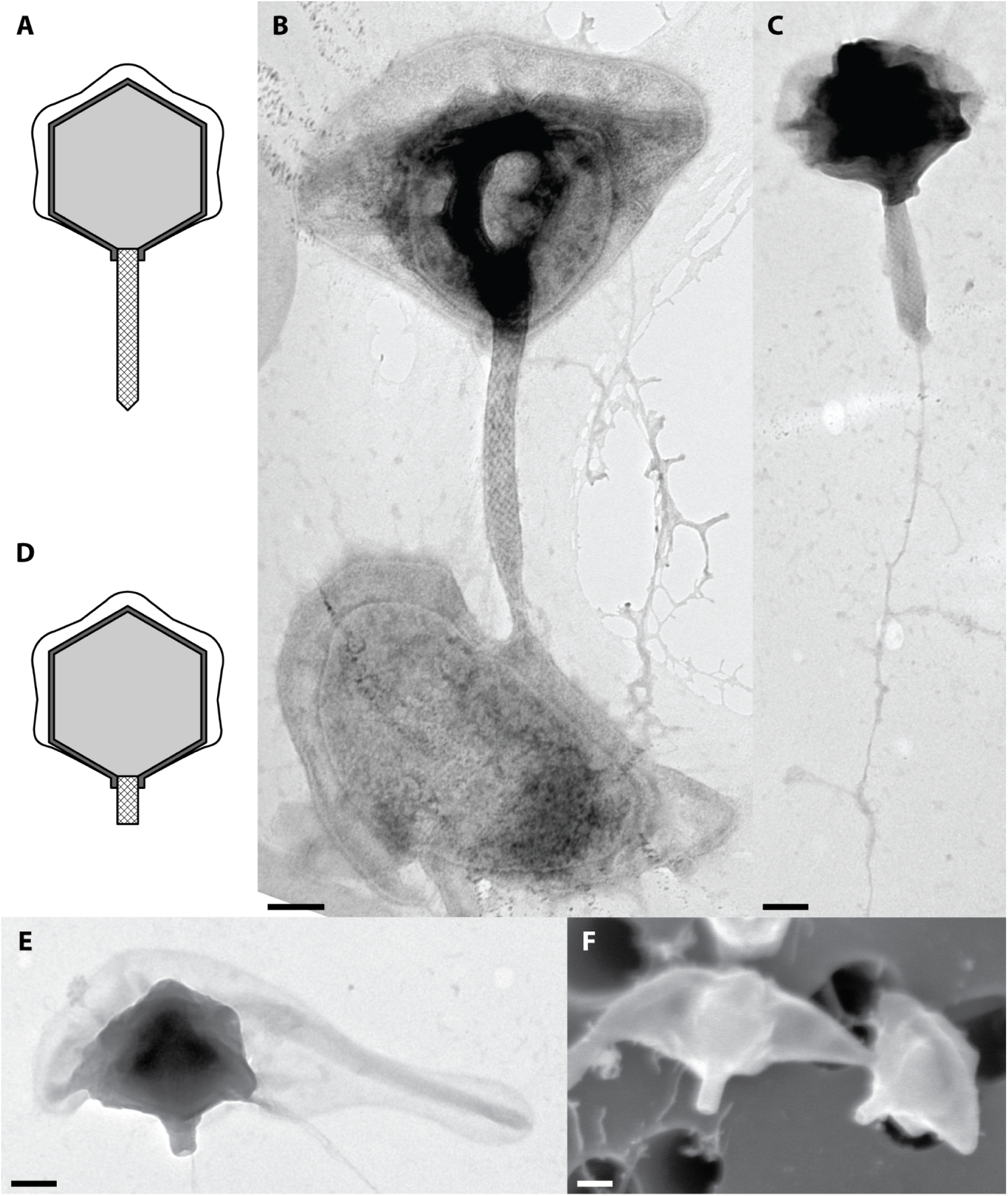
(A) Cartoon representation of the FloV-SA1 spike tube ejected from the virion’s portal. The pattern found on the spike is similar to that of a biaxial braided tube. (B, C) Larger framed versions of the images shown in Fig. 1 I and J, respectively, showing the extrusion of DNA-like material from the end of the spike. (D) Cartoon representation of a shortened spike tube, seen in some virions, such as those shown in (E) and (F). It is unclear whether the shortened spike is full-length, broken, or only partially extended. All scale bars equal 100 nm.

**Supplementary Fig. S3.**
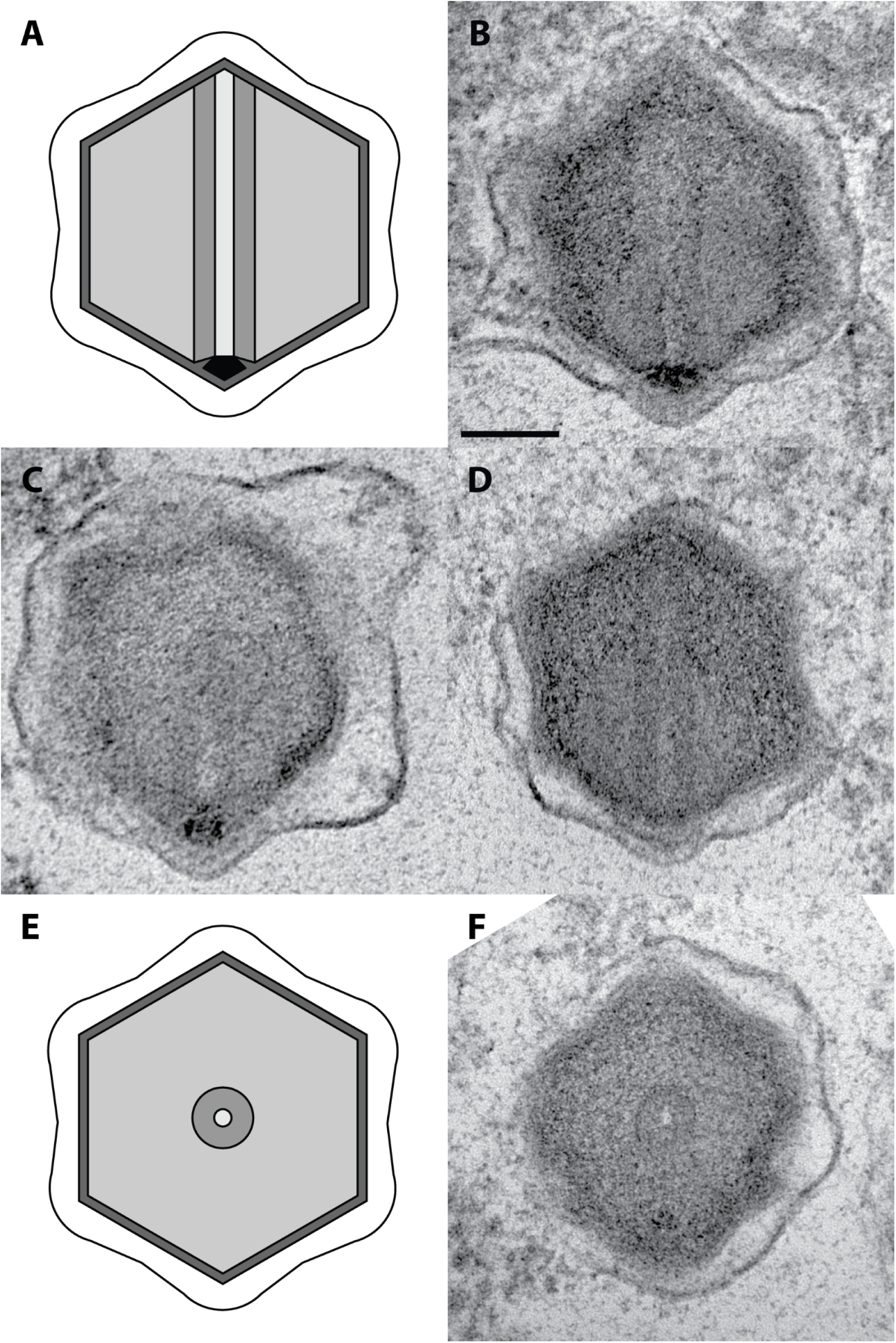
(A) Cartoon representation of ultrathin sectioned FloV-SA1 virions, such as those in (B–D), showing the presence of a cylindrical core that is hypothesized to be the unejected spike tube. (E) Cartoon representation of the virion in (F), which appears to be a transverse section of the cylindrical core. Scale bar in (B) equals 100 nm and applies to all images.

**Supplementary Fig. S4.**
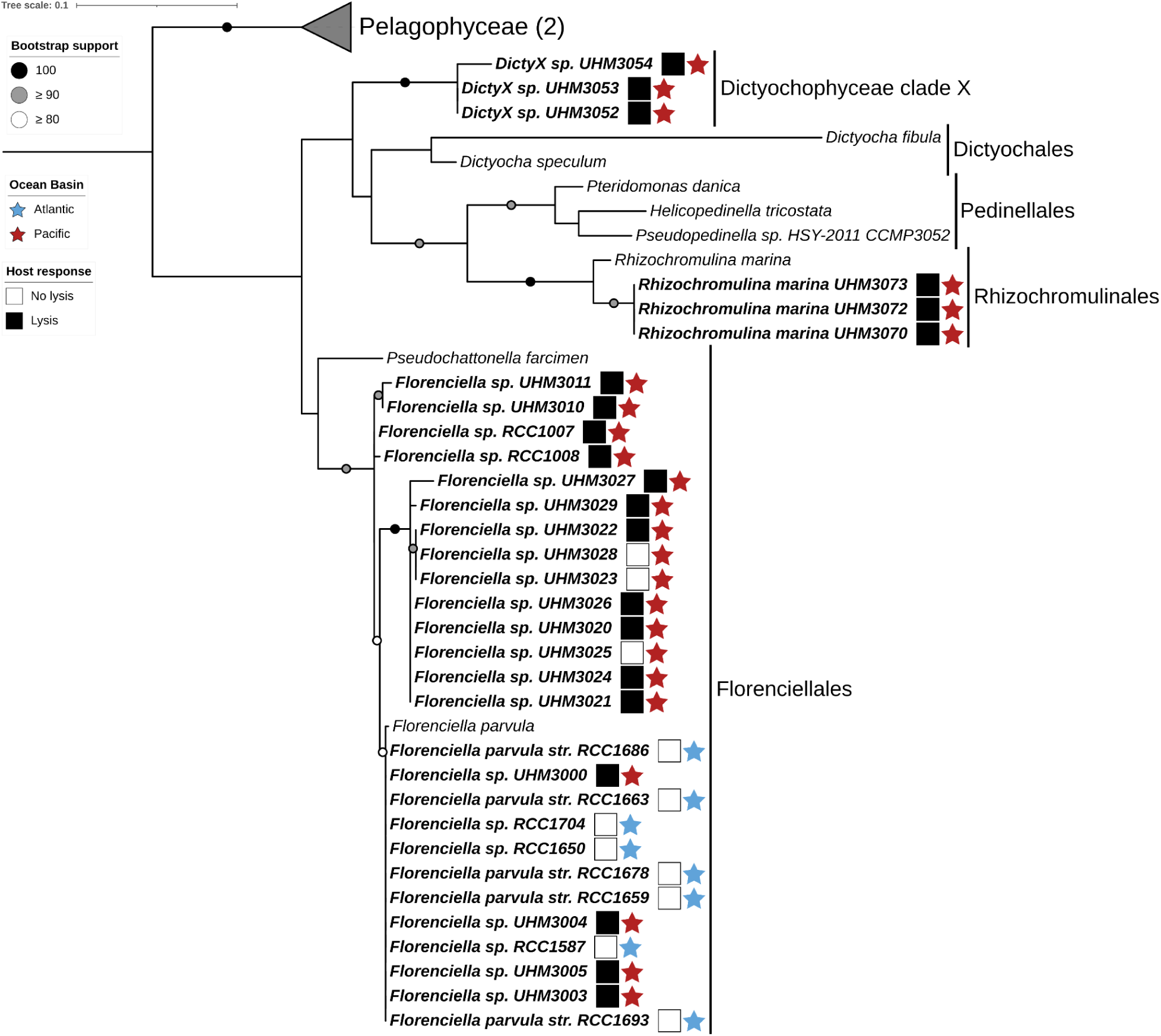
Phylogeny of cultivated Dictyochophyceae isolates with a Pelagophyceae outgroup, showing algal isolates that were challenged with FloV-SA1 (n = 32; bold), the subsequent host response (square; black fill for lysis or empty for no lysis), and the ocean basin where the isolates were collected (star; blue for Atlantic, red for Pacific). Evolutionary relationships were based on partial 18S rRNA gene sequences using a maximum likelihood (ML) model. The tree scale represents nucleotide substitutions.

**Supplementary Fig. S5.**
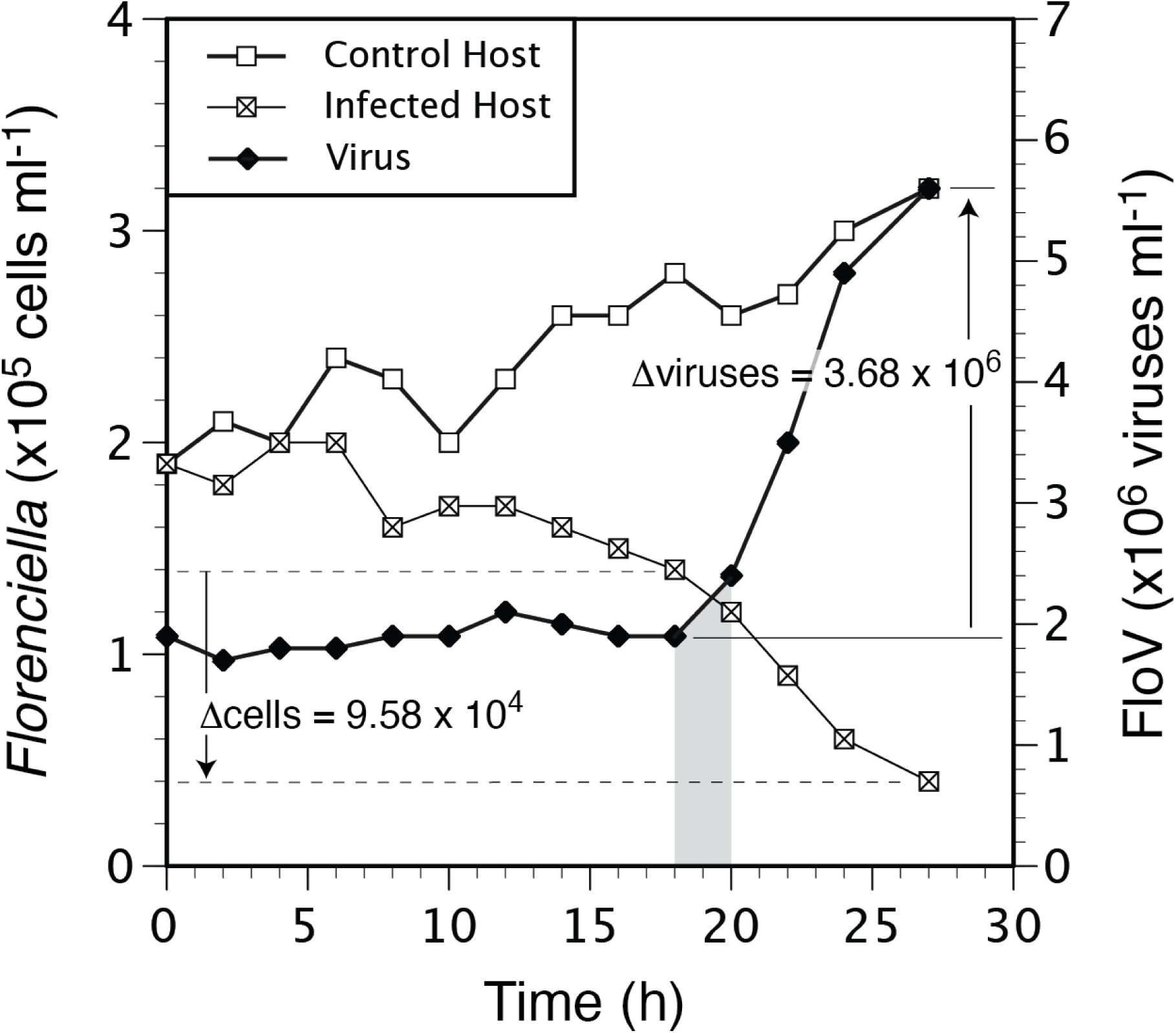
Representative experiment to determine latent period and burst size. Virus was added at time zero and the end of the latent period estimated as the time at which virion concentration begins to rise (shaded area; between 18 and 20 hrs). Burst size was calculated as the increase in virions, divided by the number of cells lost over the same time period. In this case the change in viruses and cells was determined from the end of the latent (18 h) to the last time point (27 h), resulting in an estimated burst size of 38 virions released per cell. The average from multiple such experiments suggest a burst size of 46± 8.

**Supplementary Fig. S6.**
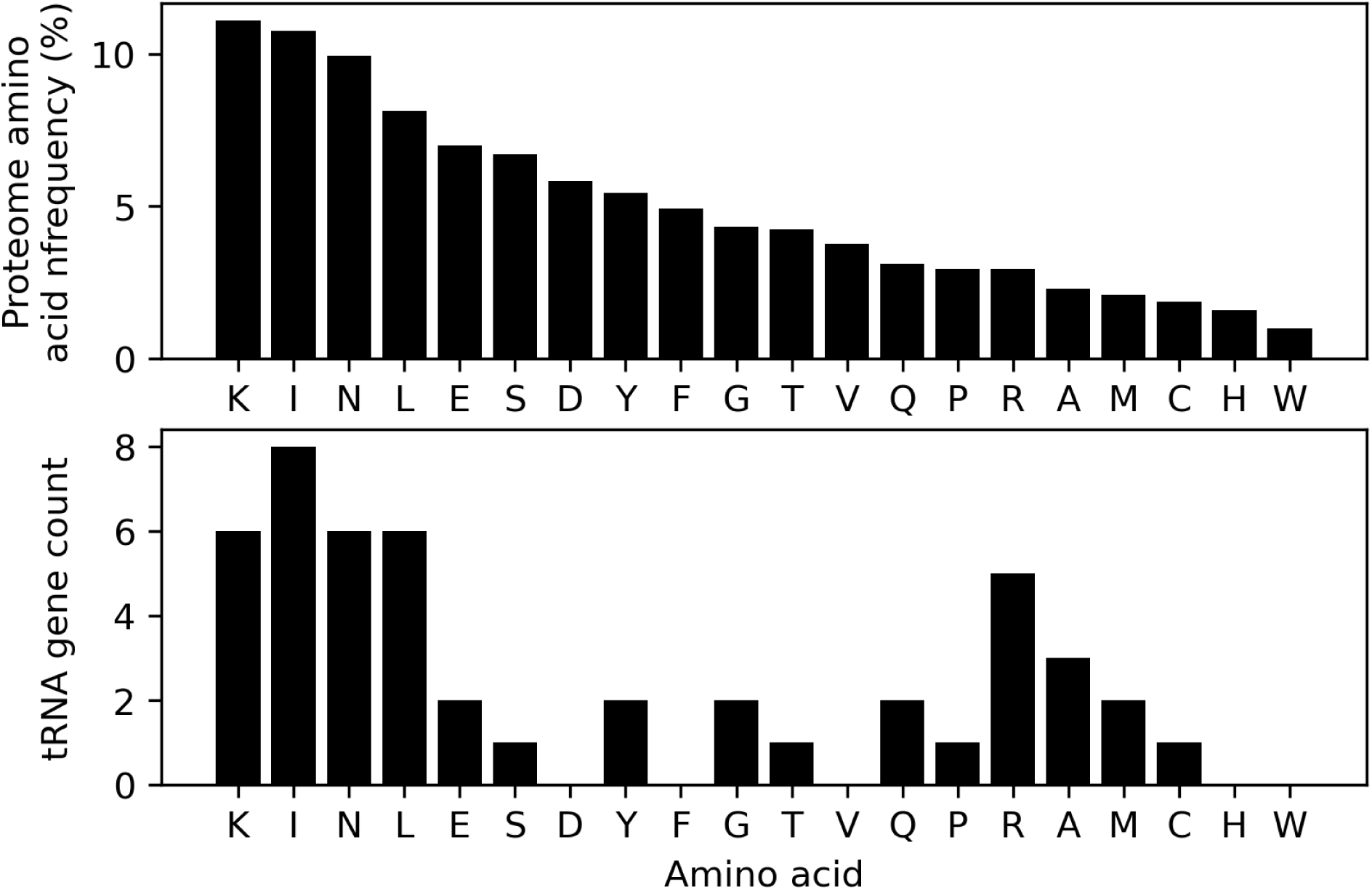
Frequency of amino acids encoded by the FloV-SA1 proteome (top), compared to the frequency of different tRNA genes found in the FloV-SA1 genome (bottom). The most frequent tRNA genes correspond to the most frequent AAs in the proteome.

**Supplementary Fig. S7.**
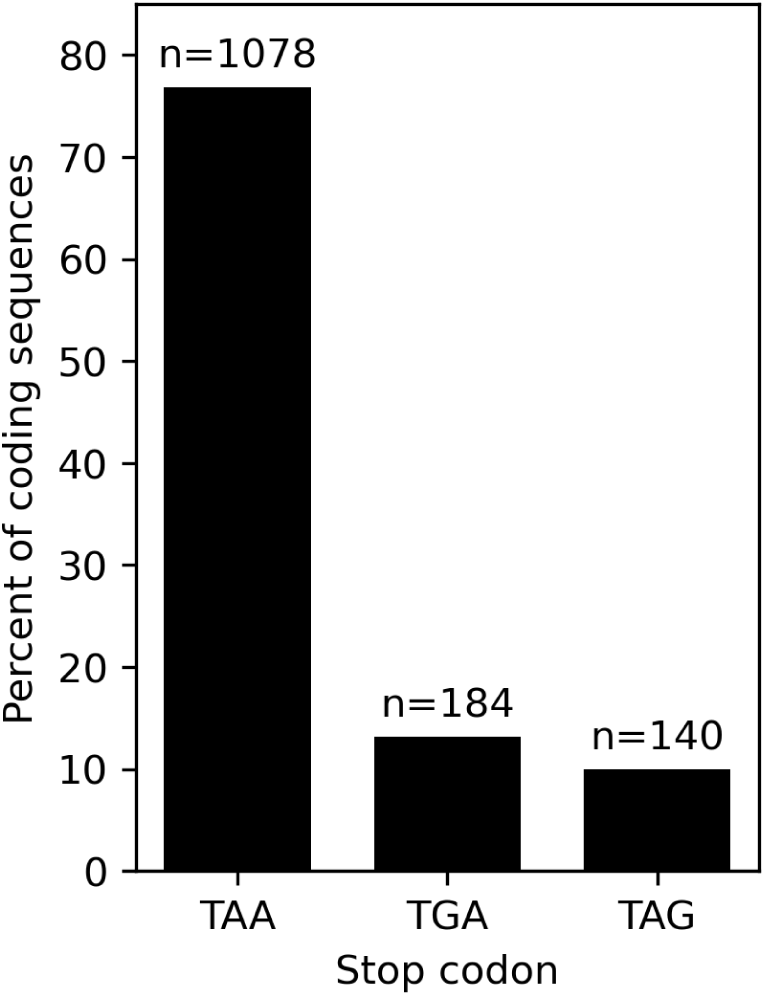
Percent of coding sequences terminated with different stop codons. The TAA stop codon is used to terminate 77% of CDSs, despite FloV-SA1 encoding an anti-TAA suppressor tRNA.

**Supplementary Fig. S8.**
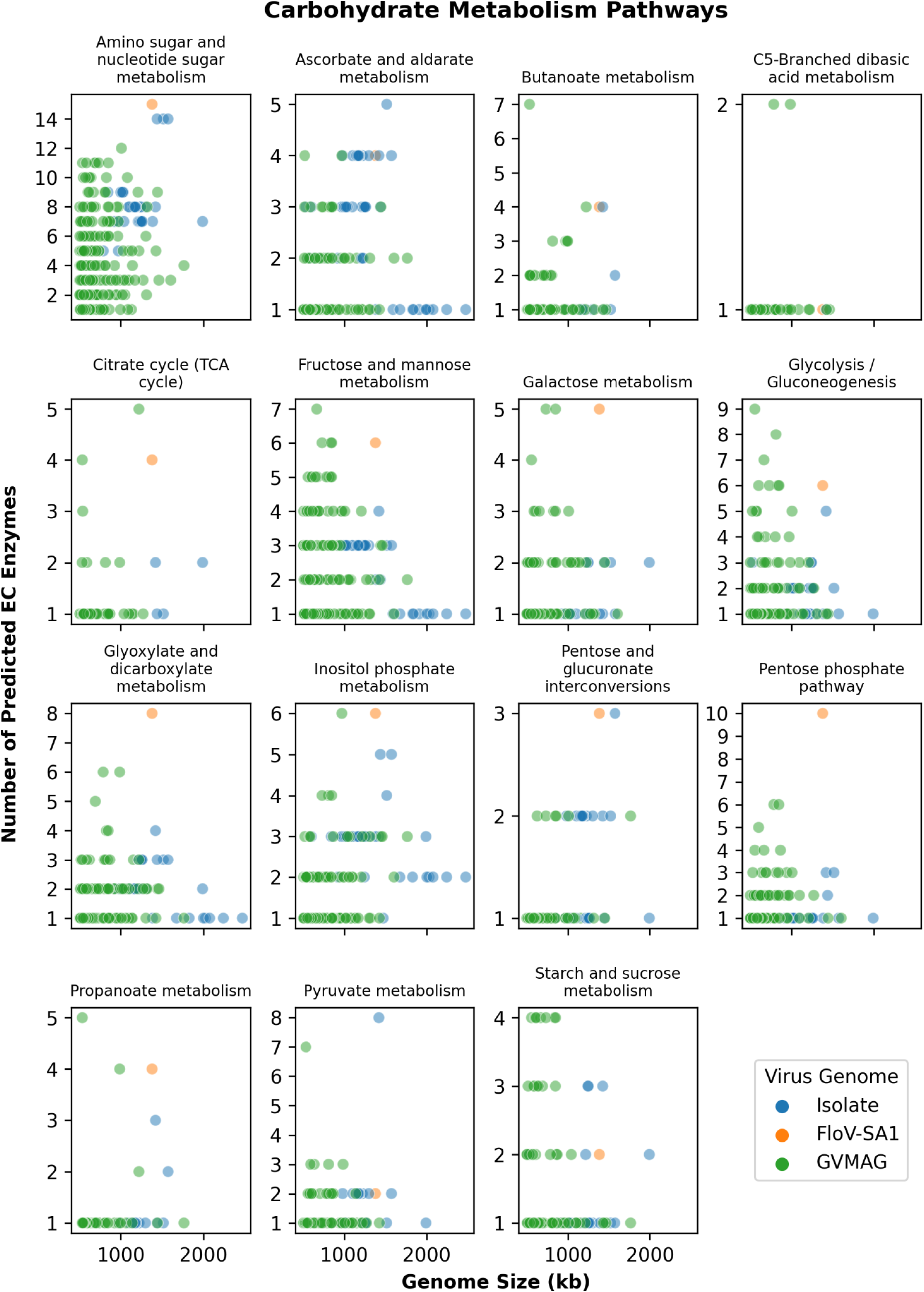
Occurrence of enzymes related to carbohydrate metabolism per genome comparing giant virus isolates (blue), MAGs (green), and FloV-SA1 (orange).

**Supplementary Fig. S9.**
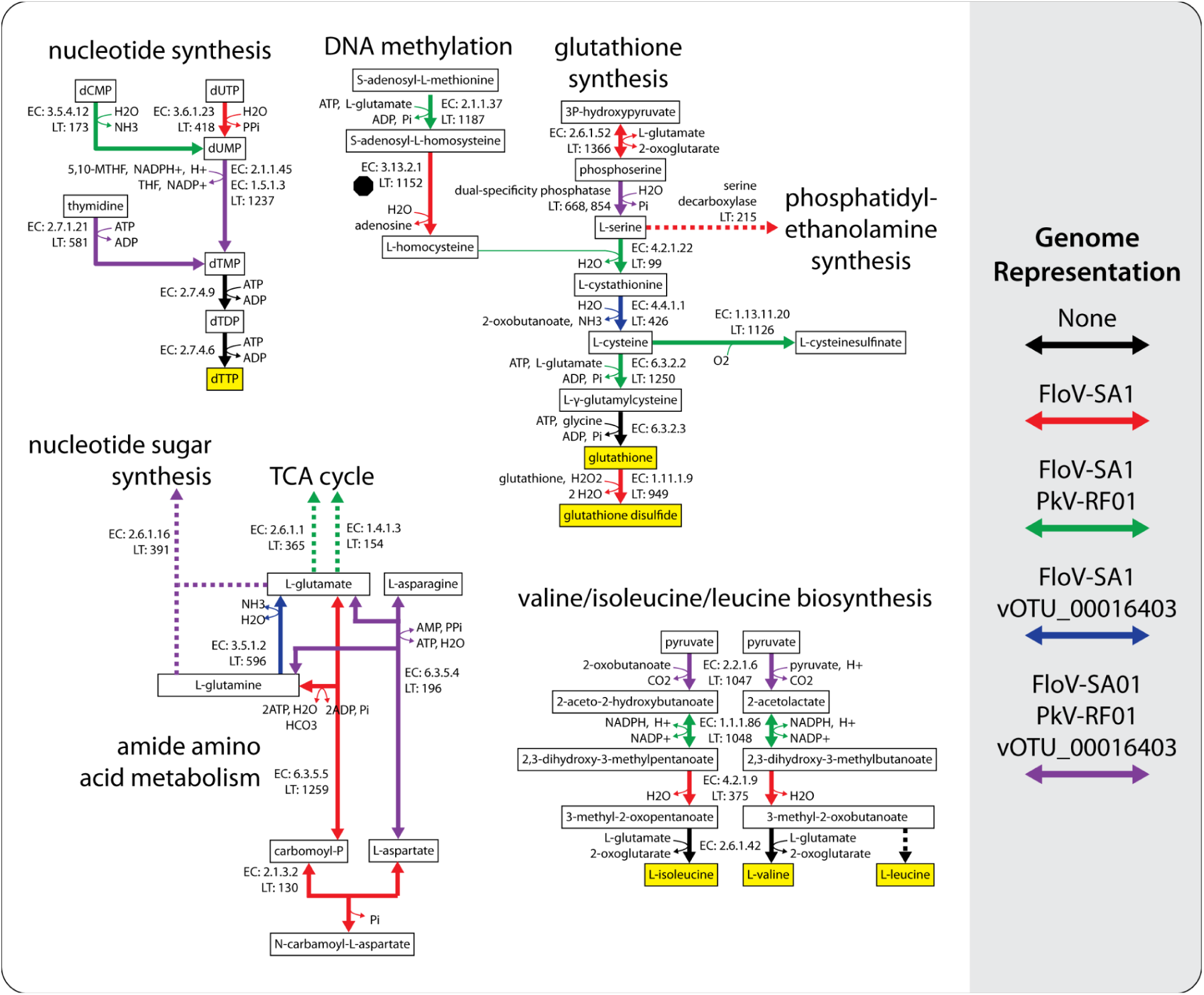
Auxiliary viral genes for enzymatic and biosynthesis pathways predicted in FloV-SA1 (red), FloV-SA1 and its closest-related known isolate (PkV-RF01, green), FloV-SA1 and its closest-related vOTUs (vOTU_00016403, blue), all three viral genomes (purple), and none of the viral genomes (black).

**Supplementary Fig. S10.**
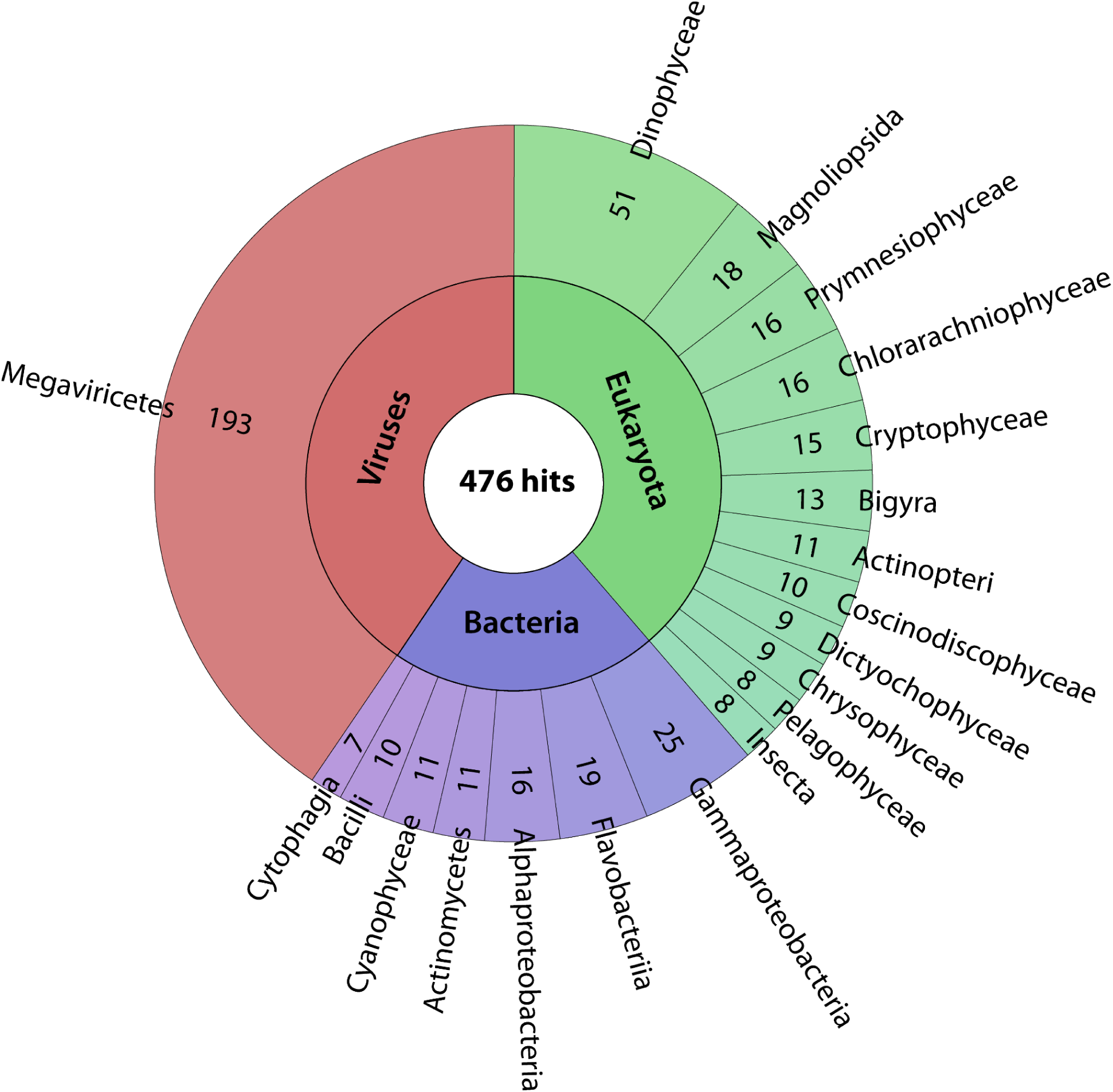
Taxonomic class distribution of blastp top hits for FloV-SA1 CDSs and pseudogenes against a combined database of NCBI RefSeq and MMETSP proteins. Only 476 of the 1415 FloV-SA1 proteins queried had blastp hits to this database. The majority of eukaryotic hits were to class Dinophyceae, compared with much fewer hits to the class of FloV-SA1’s known hosts, Dicytochophyceae.

**Supplementary Fig. S11.**
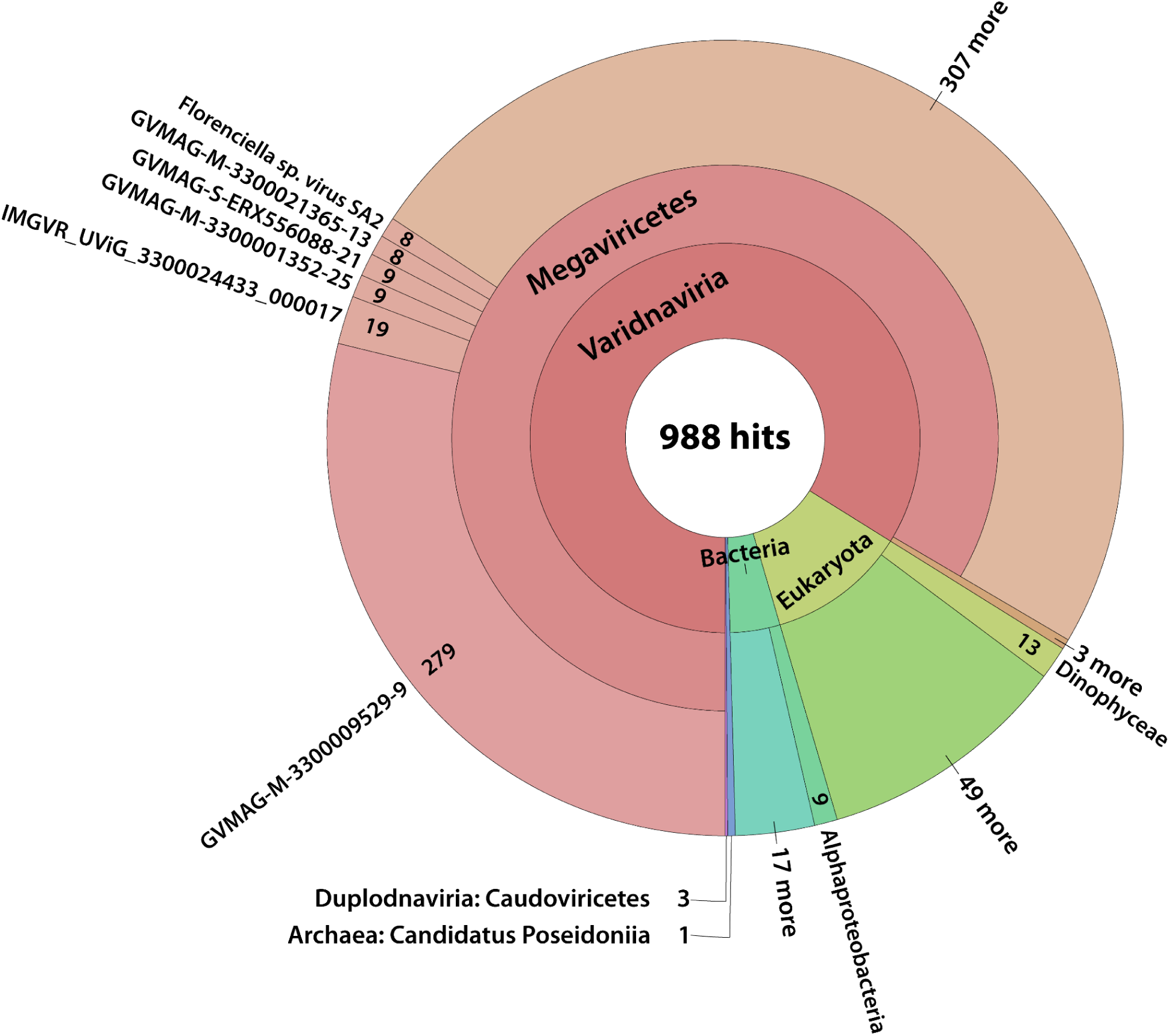
Taxonomy distribution of blastp top hits for FloV-SA1 CDSs and pseudogenes against a combined database of NCBI nr (non-redundant proteins), MMETSP, and IMGVR. The innermost ring represents cellular domain or virus realm, followed by cell or virus class, and cell or virus species/strain/GVMAG ID. 988 of the 1415 FloV-SA1 proteins queried had blastp hits to this database, with the majority (28% of hits) matching GVMAG-M-3300009529-9 (vOTU_00016403), which is FloV-SA1’s closest known phylogenetic relative. Only 13 (1.3%) top hits matched the class of FloV-SA1’s known hosts, and 8 (0.8%) top hits matched FloV-SA2, another virus known to infect the same Florenciella sp.

**Supplementary Fig. S12.**
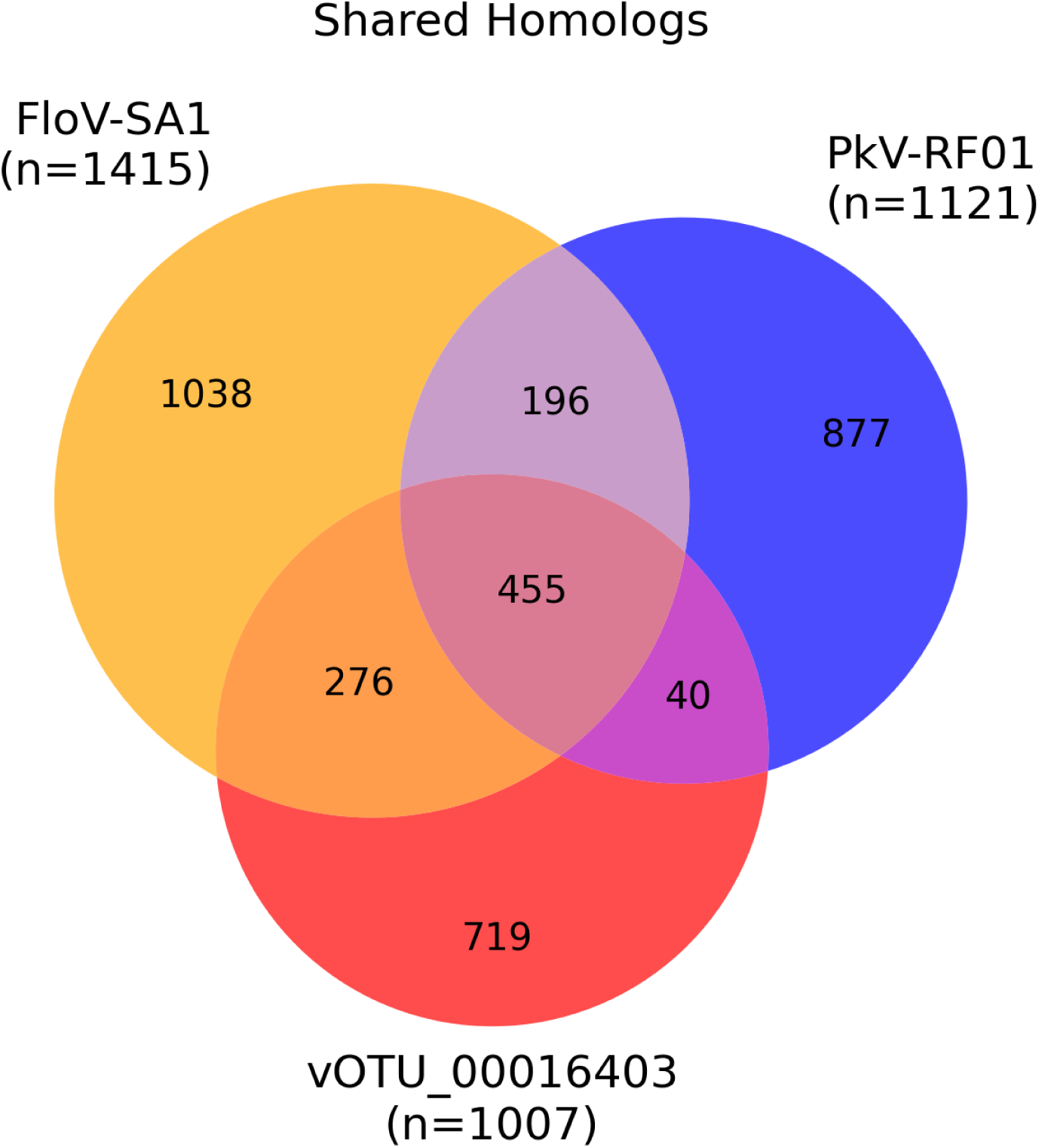
Venn diagram of putative shared homologues between FloV-SA1, PkV-RF01, and vOTU_00016403. FloV-SA1 shares a higher number of homologs with vOTU_00016403, its closest-known phylogenetic relative.

